# Repurposing Conventional Microbiological Media to Broaden Bacterial Cellulose Landscape Uses

**DOI:** 10.64898/2026.12.10.772563

**Authors:** Guillem Wetherell Mateu, Asier R. Muguruza, Muling Zeng, Nicole Jiménez-Majano, Sergi Diaz-Permanyer, Erlantz Lizundia, Nastassia Knödlseder, Pablo Guardia, Anna Laromaine, Anna Roig

## Abstract

Bacterial cellulose (BC) has emerged as a promising hydrogel in biomedical applications due to its exceptional purity, biocompatibility, mechanical strength, and biodegradability. However, its potential to expand the landscape of novel living materials remains unexplored. This study reports on novel media combinations, not previously used for BC biosynthesis, that enhance BC yield and expand the use of BC as a 3D host for other living organisms. For that, Lysogeny Broth (LB), Brain Heart Infusion (BHI), and Man-Rogosa-Sharpe (MRS) media were combined with Hestrin-Schramm (HS). LB and BHI support high viability of a wide range of bacterial species, whereas MRS is suitable for anaerobic ones. Additionally, the effect of supplementing the growth media with glycerol (Gly) was examined. The comparative analysis of all resulting BC pellicles indicates that new media combinations significantly enhance BC yield while preserving the biopolymer’s physicochemical properties. The highest yield (4-fold increase over standard conditions) was achieved with HS:MRS at a 1:1 ratio and 5% Gly (v/v %). The developed platform enabled the integration of co-culture systems, allowing the simultaneous cultivation of cellulose-producing bacteria and secondary microorganisms (demonstrated with *E. coli*) within a single process. Life Cycle Assessment (LCA) was conducted to evaluate the sustainability of the production. The combined experimental and sustainability analysis establishes a framework for the rational design of resource-efficient and environmentally responsible BC production systems. This reported approach provides a versatile route for the sustainable fabrication of functional living biomaterials while preserving production efficiency.

## 1. Introduction

Among cellulose-based materials, bacterial cellulose (BC) stands out for its exceptional purity (>99%),^1^ nanoscale fibrous architecture,^2^ and tuneable physicochemical properties. BC is synthesized by non-pathogenic, aerobic Gram-negative bacteria, primarily from the genera *Rhizobium*, *Azotobacter*, and *Komagataeibacter*.^3^ Among them, *Komagataeibacter xylinus* (*K. xylinus*) is the most extensively studied one due to its well-characterized metabolic pathways, stable cellulose production, and potential scalability.^4^ BC biosynthesis occurs at the bacterial cell membrane and is regulated by the cellulose-synthesizing (acs) operon.^5^ In this process, glucose is converted into uridine diphosphate (UDP)-glucose polymerized by membrane-bound cellulose synthase complexes to form β-1,4-glucan chains. These are secreted and self-assembled into a three-dimensional nanofibrillar network stabilized by hydrogen bonding.^6^ The resulting hydrogel exhibits excellent mechanical strength and thermal stability,^7^ water-holding capacity, and biocompatibility, enabling applications in wound dressings, tissue engineering, filtration technologies and textiles, among others.^,8–10^

Hestrin-Schramm (HS) medium, comprising mainly glucose, yeast extract, and peptone,^3^ is the laboratory benchmark for *K. xylinus* cultivation. Still, it is cost-intensive and prone to pH drift due to the accumulation of gluconic acid.^11^ In the literature, BC yields of approximately 0.5 - 3 mg/mL are typically reported for *K. xylinus* cultured for 7 days in HS medium under aerobic conditions at 30 °C. However, remarkable improvements have been reported in some cases, with yields reaching 3 - 8 mg/mL^12^ and, in some instances, up to 17 - 23 mg/mL.^13^ Those have been achieved through often complex strategies, including optimization of culture conditions, media composition, and genetic or metabolic modifications.

Building on these findings, various studies have explored specific approaches to improve BC production. Alternative carbon and nitrogen sources, or engineered strains to enhance biosynthesis. Refined sugars such as sucrose, fructose, mannitol, and galactosamine^14^ have been tested to improve metabolic efficiency, although outcomes remain strain- and process-dependent. Low-cost substrates derived from agro-industrial residues, such as fruit and vegetable wastes, bagasse hydrolysates, and lipid fermentation effluents, have also been evaluated to reduce production costs.^15^ Replacing expensive nitrogen sources like yeast extract and peptone with industrial by-products such as corn steep liquor has shown promise. However, batch-to-batch variability in micronutrient composition can affect performance.^16^ Beyond media optimization, metabolic and genetic engineering strategies, including overexpression of genes in the glucose-to-UDP-glucose pathway or the *acs* operon, have been reported to significantly increase cellulose production.^10,17^ Additionally, glycerol (Gly) as a carbon source^18^ not only enhances yield but may also influence key enzymatic activities involved in BC biosynthesis by serving as an additional energy source.^19^ Nonetheless, comparative studies that methodically evaluate BC production and the resulting material´s structure and properties across different bacterial media combinations in the same laboratory are still scarce.

Our working hypothesis is that by combining HS with other microbiological media that have not been previously investigated for BC production, BC can be produced, and more importantly, the applicability landscape of BC could be expanded, enabling the development of new living materials (LMs).

For that, the combination of HS medium with three other standardized microbiological media, Lysogeny Broth (LB), Brain Heart Infusion (BHI), and Man-Rogosa-Sharpe (MRS), on the production efficiency of BC from *K. xylinus* was systematically investigated. These media were selected to represent some of the most used microbial growth environments. Specifically, LB and BHI are nutrient-rich formulations that promote vigorous growth of a wide range of aerobic and facultative anaerobic bacterial species, providing diverse carbon and nitrogen sources that could potentially enhance the metabolic activity of *K. xylinus*. In contrast, MRS medium, traditionally used for cultivating lactic acid bacteria (*Lactobacillales*) under anaerobic (oxygen-free) or microaerophilic (low oxygen) conditions, provides a composition rich in vitamins and growth factors that may modulate cellulose biosynthesis. Additionally, Gly supplementation was evaluated to assess its effect on BC production. The resulting BC hydrogels were physico-chemically characterized and compared with those obtained under standard production conditions (HS medium, 30 °C).

LMs are 3D systems that incorporate living cells to produce functional, dynamic materials with sustained action over time. Although such composites have shown activity for antimicrobial and probiotic applications,^20,21^ their broader implementation is constrained by incompatibilities between the optimal conditions for BC production and the simultaneous growth of the microorganism of interest.^22,23^ Hence, as a proof of concept, this study also explores the potential integration of an additional living microorganism (*E .coli*) within the BC matrix in a one-pot strategy.^24^

Finally, the sustainability of BC biosynthesis at the laboratory scale was also evaluated through life cycle assessment (LCA), a systematic method for quantifying the environmental impacts of a process across multiple categories, in accordance with International Organization for Standardization (ISO) 14040 and 14044 standards.^25,26^ This study offers a comprehensive examination of how these BC productions impact the environment, from raw material sourcing to the final product. Conducting early-stage LCA studies is particularly valuable, as it enables researchers to identify critical environmental trade-offs, highlight areas for improvement.^27–29^ By integrating these assessments into the development of LMs, researchers could ensure that advanced functionality is aligned with environmental responsibility.

## 2. Materials and methods

### 2.1. Materials

*Komagataeibacter* (*K.*) *xylinus* (CECT 473, ATCC 11142) and *Escherichia (E.) coli* (K12) were obtained from the Spanish collection of type cultures (CECT, Colección Española de Cultivos Tipo, Valencia, Spain). Dextrose, peptone, tryptone, yeast extract, bacteriological agar, and Brain-Heart Infusion (BHI) powder were purchased from Condalab (Torrejón de Ardoz, Spain), and NaOH, Na_2_HPO_4_·12H_2_O, citric acid monohydrate, glycerol, sodium acetate trihydrate, and Cellulase (from *Trichoderma* spp.) were purchased from Sigma Aldrich (Massachusetts, USA). The already prepared De Man, Rogosa and Sharpe (2 % dextrose) (MRS) medium was purchased from Oxoid (Hampshire, United Kingdom). Ethanol was purchased from Panreac AppliChem (Castellar del Vallès, Spain). All materials were used as received without further purification.

### 2.2. Methods

#### 2.2.1. **Preparation of media combinations**

Media combinations were prepared by mixing HS with the respective test media at a 1:1 volume ratio. The test media investigated included BHI, MRS, and LB broth. Preparation of individual media components was conducted separately: each medium was prepared and autoclaved independently to prevent undesirable chemical reactions that could occur during co-autoclaving. Subsequently, sterile media were combined aseptically in appropriate ratios under laminar flow conditions. Gly was added post-sterilization at a final concentration of 5 % (v/v). The glycerol-containing media were then sterilized by filtration through 0.22 µm membrane filters. This stepwise approach ensured a sterile, well-controlled final medium mixture suitable for subsequent bacterial cellulose production assays.

The concentrations of the components in each medium are listed in **Table S1**. Note that BHI and MRS contain complex mixtures with brain-heart infusion and beef extracts, which do not allow accurate determination.

#### 2.2.2. Production of Bacterial cellulose (BC)

BC was produced from *K. xylinus* following established protocols. Briefly, freeze-dried *K. xylinus* was grown on solid HS agar plates. A full inoculating loop of colonies was captured and expanded in liquid HS medium (5 mL) for 7 days at 30 °C and 60 % relative humidity (RH). Next, 0.5 mL of the expanded *K. xylinus* inoculum was diluted in 4.5 mL of fresh HS medium and incubated for an additional 7 days at 30°C and 60 % RH. This step was repeated twice. Finally, the inoculum was diluted 1:14 (v:v), with a final volume of 2 mL per well, in the desired medium composition (Full details of media composition in **Table S1**) and incubated for 7 days at 30 °C and 60 % RH. BC grew in the liquid-air interface.

Produced BC films were washed through sequential washings involving a water:ethanol solution (room temperature, 10 min), water (100 °C, 2 x 30 min), 0.1 M aqueous NaOH solution (100 °C, 2 x 30 min) and several washings with MilliQ water until neutral pH was achieved. BC films were dried at 60 °C for 18 h between Teflon plates with a 500 g weight placed on them (unless otherwise noted).

All syntheses were carried out in a 24-well plate (surface treated Virgin-grade crystal polystyrene (USP Class VI) well plates, Lab Box, Spain), and three biological replicates (N = 3) of each incubation condition were performed to explore the method’s biological reproducibility and the biological heterogeneity of the produced BC films.

#### 2.2.3. *K. xylinus* growth in new media

The viability and proliferation of *K. xylinus* after 7 days of incubation in liquid media (30 °C, 60 % RH) was determined by CFU enumeration from HS agar plates incubated at 30 °C and 60 % RH for 10 days. Growth was estimated as the sum of the bacterial cells in the culture supernatant and those included within the formed BC film after cellulose digestion (5 mg/mL cellulose in 0.05 M sodium acetate buffer (pH 5.5), 30 °C for 2 h), (N=3).

#### 2.2.4. pH determination in BC cultures

Medium acidification was analysed by measuring the pH of the culture medium at time 0 and 7 days of incubation using a SeveEeasy™ Meter Toledo pH meter, (N=3).

#### 2.2.5. Evaluation of Carbon Source Consumption: Glucose and Glycerol

Initial and residual glucose and glycerol concentrations were quantified in all culture media using the Glucose (GO) Assay Kit (GAGO20, Sigma-Aldrich) and the Glycerol Assay Kit (MAK117, Sigma-Aldrich). Prior to analysis, culture supernatants were separated from cells by filtration through a 0.22 µm membrane and, when necessary, diluted in MilliQ waterto fall within the linear range of each assay. Absorbance was measured at 540 nm for glucose and 570 nm for glycerol using a microplate reader (SpectraMax iD3 instrument, Molecular Devices, USA), and concentrations were calculated by interpolation against a calibration curve prepared with known standard concentrations for each analyte. All measurements were performed in triplicate and are expressed as mean ± standard deviation, in g/L for glucose and mg/dL for glycerol. The percentage of substrate consumed for each condition was calculated as (S₀ − Sf)/S₀ × 100, where S₀ and Sf represent the initial and final (residual) substrate concentrations.

#### 2.2.6. Dehydration and rehydration experiments

The dehydration rate of washed samples was measured at 37 °C for 24 h. Samples were placed on a Teflon plate and placed in an oven at 37 °C, and weighted every hour for the first 7 h and after 24 h of drying. Rehydration experiments were performed with oven-dried and freeze-dried (Lyoquest-85 instrument at -85 °C and 5 Pa for 72 h) samples. Samples were immersed in 5 mL PBS buffer (0.1 M, pH 7.4) at 37 °C under mild shaking (100 rpm) and their weight was monitored over 48 h, (N = 3).

#### 2.2.7. Fourier transformed infra-red spectroscopy with attenuated total reflectance (FTIR-ATR)

FTIR-ATR of dried films was performed using a JASCO FT/IR 4700 (JASCO) instrument, equipped with a monolithic diamond crystal, with a 2 cm^-1^ resolution between 4000 and 550 cm^-1^. Films were folded twice before the measurements. Baseline correction of the obtained data was performed before normalization.

#### 2.2.8. X-ray diffraction (XRD)

X-ray patterns of dried BC films were recorded using a Siemens, D-5000 (Malvern Panalytical, Malvern, United Kingdom) diffractometer equipped with a Cu anode with λ = 1.5456 Å between 5° and 60° 2θ using a step of 0.02°. All samples were placed on a silicon wafer. Sample’s crystallinity index (CrI) was estimated following the Segal method (Eq. 1),^30^ where the intensity peak at (200) represents the crystalline part I_(200)_, and the minimum between the (200) and (110) peaks represents the amorphous part (I_(am)_), (N=3).

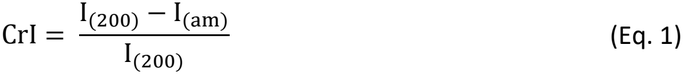

#### 2.2.9. Scanning Electron Microscopy (SEM)

SEM imaging was performed using a Quanta Fei 200 FEG instrument (Oregon, USA) at low vacuum (60 Pa), 5 kV filament voltage, and a 10 mm working distance. BC samples were freeze-dried (Lyoquest-85 instrument at -85 °C and 5 Pa for 72 h) and coated with an Au-Pd coating (*ca* 2 nm). The fibre width distribution was estimated using 100 independent measurements per biological replicate (N = 3, n = 100). The surface porosity (Φ_S_) and average pore size (Ø_S_) of the samples were estimated using ImageJ analysis following a previously reported methodology ^31^ and overall porosity (Φ_T_) was calculated using (Eq 2) assuming a ρ_cellulose_ = 1.5 g/cm^3^ ^32^ for all samples, (N = 3).

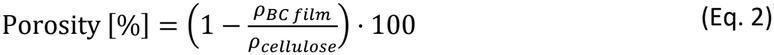

#### 2.2.10. Thermogravimetric Analysis coupled with Differential Scanning Calorimetry (TGA-DSC)

Thermal degradation of samples was determined using a NETZSCH-STA 449 F1 Jupiter instrument (Selb, Germany) under air from 30 °C to 800 °C at a 10 °C/min heating rate. All samples were dried overnight at 60 °C prior to the measurements. Depicted results are based on an arbitrarily selected sample (N = 1).

#### 2.2.11. Optical transparency

The optical transparency of the dried films was evaluated with a JASCO 770 UV/Vis spectrometer (Heckmondwike, United Kingdom). The solid-state absorption spectrum was measured between 200 and 800 nm, with a 2 nm step size and a recording speed of 400 nm/min. Transparency was determined with respect to the air’s transmittance in the visible range (380-750 nm) and normalised based on the average thickness of each material, (N = 3).

#### 2.2.12. Biosynthesis of BC in the presence of *E. coli*

For the *in-situ* production of *E. coli* (K12) in BC materials (BC@*E. coli*), *K. xylinus* was incubated for 4 days under standard conditions (30 °C, 60 % HR and static conditions) in HS, HS:LB and HS:LB+Gly media. On day 4, *E. coli* was introduced (6 x 10^4^ CFU/mL) and incubation continued for another 3 days at 60 rpm to ensure *E. coli* incorporation within the BC matrix. *E. coli* content in the BC was determined using LB agar (1-day incubation at 37 °C) after BC digestion (5 mg/mL cellulase in sodium acetate buffer (0.05M, pH 5.5) at 30 °C for 2 h). The *K. xylinus* final concentration could not be determined because both species grow simultaneously in HS agar at 30 °C.

#### 2.2.13. Leakage and viability of BC@*E. coli* composites

After synthesis, all LMs (BC@*E.coli*) were gently washed with phosphate-buffered saline (PBS) to remove non-embedded bacteria. To determine the initial bacterial load, three LMs per condition were enzymatically digested immediately after washing, and the concentration of *E. coli* was quantified as total CFU. For leakage assessment, intact LMs were incubated in PBS at room temperature under static conditions. At predetermined time points (2, 4, 6 and 24 h), aliquots of the surrounding medium were collected to quantify bacteria released from the LMs. At the end of the incubation period, the remaining LMs were digested as described in section 2.2.3 to determine the final embedded *E. coli* concentration.

#### 2.2.14. Storage and viability of BC@*E. coli* composites

The long-term bacterial viability of BC@*E. coli* was explored using two distinct storage strategies. As a reference, viable *E. coli* in freshly produced BC@*E. coli* composites were quantified by CFU enumeration after cellulase digestion (full procedure explained in section 2.2.3).

On the one hand, some BC@*E. coli* composites were kept at 4 °C in the same growing media in which they were produced. On the other hand, other BC@*E. coli* composites were transferred into a cryoprotective solution for 1 h at room temperature (PBS supplemented with 10% sucrose and 0.5% peptone), frozen at -80 °C for 24 h in the cryoprotective solution, and freeze-dried (- 85 °C, 5 Pa and 72 h). Those samples were stored at room temperature after freeze-drying. Viability was assessed at weekly intervals (1, 2, 3, and 4 weeks) by enzymatic digestion followed by CFU quantification. Before enzymatic digestion, freeze-dried samples were rehydrated in LB medium at 37°C under mild shaking for 24 hours. The depicted data is based on three biological replicates (N = 3, n = 3).

#### 2.2.15. Life Cycle Assessment (LCA)

The LCA methodology was utilized to quantify the environmental impacts of laboratory-scale BC production following different routes.^33,34^ The modelling adopts a cradle-to-gate system boundary for the use-phase of BC, and its whereabouts after use are multiple. The assessment considers raw material acquisition, its corresponding upstream processes, electricity consumption during fabrication, and the management of generated waste during production. Equipment amortization was not taken into account for analysis. The foreground life-cycle inventory is extracted from primary data (laboratory experiments). The “ecoinvent v3.11 Cut-Off Unit Processes” database and literature references were used as background data. Detailed life cycle inventories are provided in **Tables S6–S11**. To facilitate comparison, a functional unit of 1 kilogram of produced material is used throughout the study. For the life cycle impact assessment (LCIA), the OpenLCA 2.4.0 software in combination with the Environmental Footprint v3.1 midpoint impact assessment methodology was utilized ^35^ To assess the uncertainty in the climate change potential category, a Monte Carlo simulation involving 5,000 iterations was performed. From the generated probability distribution, the mean, standard deviation, and 5-95% percentile values were obtained.^36^

#### 2.2.16. Statistical analysis

The data are presented as mean ± standard deviation (SD). Statistical significance was determined by one-way or two-way ANOVA followed by a Tukey´s HSD post-hoc test. ns p > 0.05; *: 0.01 < p ≤ 0.05; **: 0.001 < p ≤ 0.01; ***: p ≤ 0.001. “N” indicates the number of biological replicates and “n” indicates the number of technical replicates per N for n>1. Statistical analysis was performed between biological replicates.

## 3. Results and discussion

### 3.1. BC production and metabolism

Even though the effect of different media composition has been previously explored, their compatibility for the simultaneous growth of cellulose-producing microbes with other microorganisms has not been fully investigated.^16,37,38^ In addition to the utility of novel conditions for co-culture strategies and the development of LMs,^24^ we investigated here the effects of novel media combinations on BC yield and its physicochemical properties. LB, BHI, and MRS media were selected as bacterial media to be combined with HS in a 1:1 volume ratio, as it was previously found to be the optimal combination ratio. LB and BHI media are widely employed due to their high viability for many aerobic bacterial species^39^. In contrast, MRS is a preferred medium for the anaerobic growth of bacterial cells, including *Lactobacillus* spp.^40^ Furthermore, the supplementation of the growth media with Gly (5 % v/v) was studied, as it has previously been reported to be an efficient carbon source for enhancing BC yield.^18^ BC was produced in HS medium with Gly concentrations ranging from 0 % to 20 % (v/v), and 5 % Gly was found to be optimal with the highest yield (**Figure S1**).

Importantly, all BC films were produced using the same initial *K. xylinus* concentration (4.5 ± 0.6 log(CFU/mL)) cultured for 7 days at 30 °C and 60 % RH. The obtained BC pellicles were cleaned as described in the methodology section. The production and cleaning process is summarized in **Figure 1A**. Hydrogels were dried for 18 h at 60 °C for yield quantification (**Figure 1C**) and further characterization. BC grew in all studied conditions except in pure LB, BHI, Gly and BHI+Gly media (**Figure 1B**).

**Figure 1.**
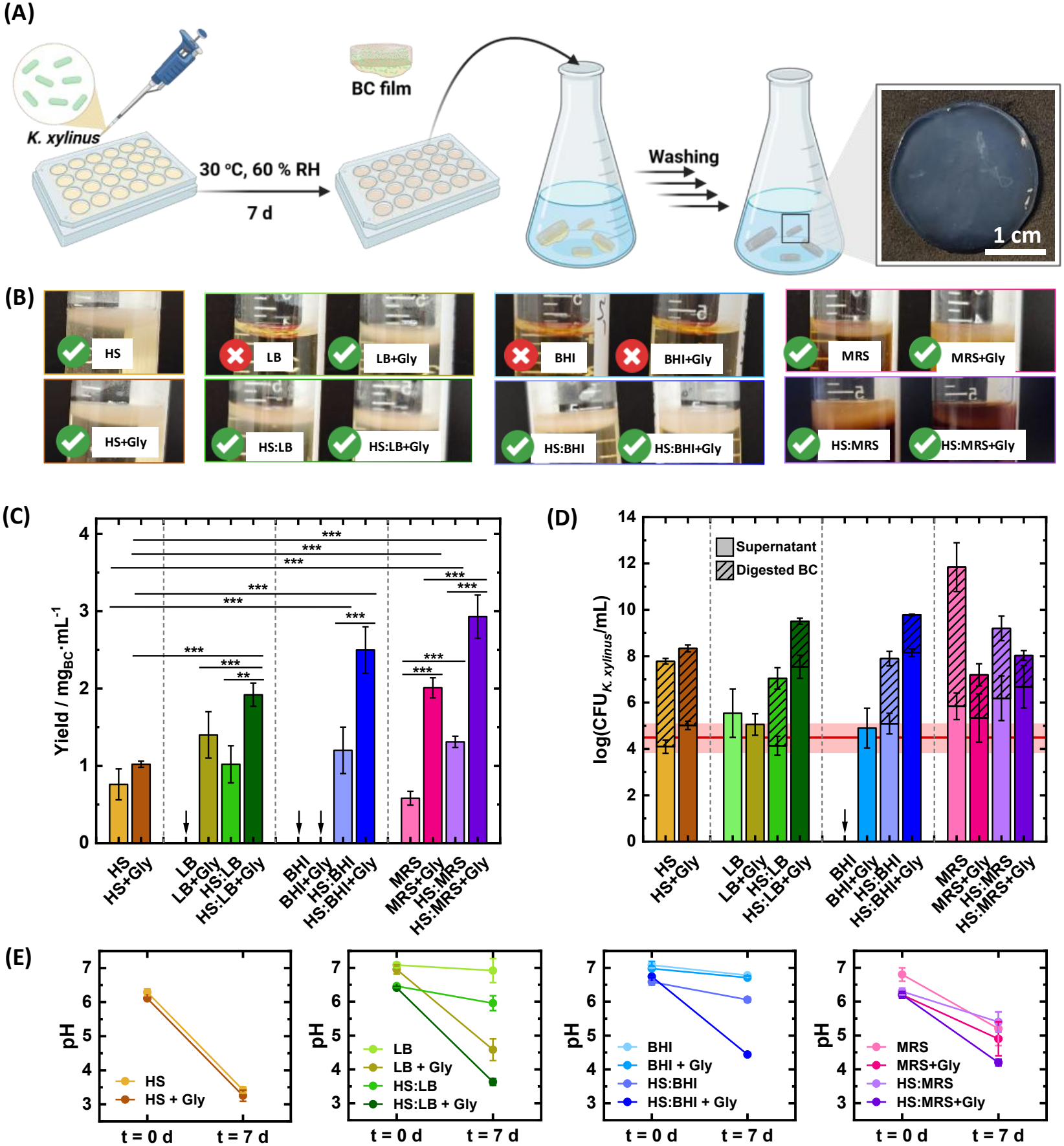
(A) Scheme of the biosynthesis and washing steps to produce BC films. (B) Images of biosynthesized BC films in different media compositions after 7 days of incubation at 30 °C and 60 % RH. (C) BC yield in the various media explored (N = 3, n = 6). (D) Viability of *K. xylinus* in the culture media and inside the BC films after 7 days of incubation (N = 3, n =1), red horizontal line indicates the initial bacterial concentration. (E) pH values of the culture media at 0 days and 7 days of incubation (N = 3, n = 1).

BC grown in standard HS conditions yielded 0.8 ± 0.2 mg_BC_/mL of dry material (**Figure 1.C**), similar to BC grown in HS media supplemented with Gly (1.02 ± 0.04 mg_BC_/mL). LB+Gly media yielded 1.4 ± 0.3 mg_BC_/mL. When combined with HS (HS:LB), a reduction in BC yield was observed (1.0 ± 0.2 mg_BC_/mL), which increased upon supplementation with Gly to 1.9 ± 0.2 mg_BC_/mL. Similar results are observed with HS:BHI and HS:BHI+Gly, where the addition of Gly increases the BC´s yield from 1.2 ± 0.3 mg_BC_/mL to 2.5 ± 0.3 mg_BC_/mL, upon Gly addition. Finally, BC biosynthesised in pure MRS media yielded 0.6 ± 0.1 mg_BC_/mL, which increased to 2.0 ± 0.1 mg_BC_/mL when it is supplemented with Gly. In HS:MRS media, BC yields increased similarly from 1.3 ± 0.1 mgBC/mL to 3.0 ± 0.1 mgBC/mL, marking the highest yield obtained in this study after Gly addition (almost 4-fold higher than in HS). Those results are gathered in **Table 1**. While Gly supplementation generally enhanced BC yield and reduced pH, this effect was not observed in HS. This suggests that Gly´s role is context-dependent and likely linked to metabolic or nutritional constraints.

**Table 1.**
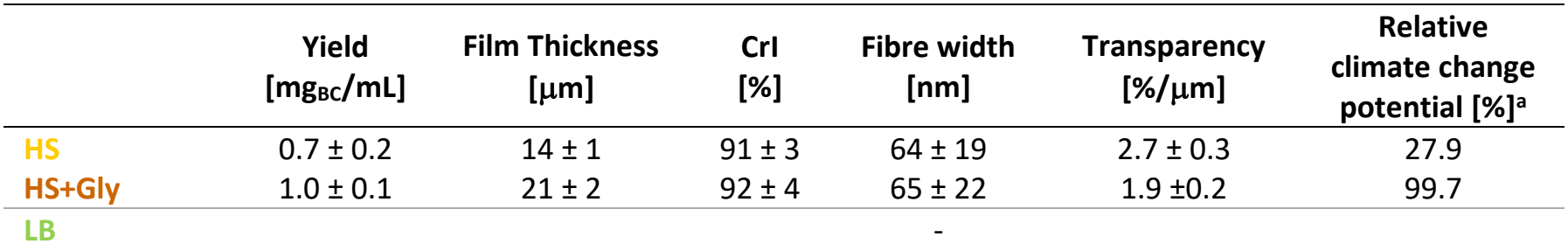
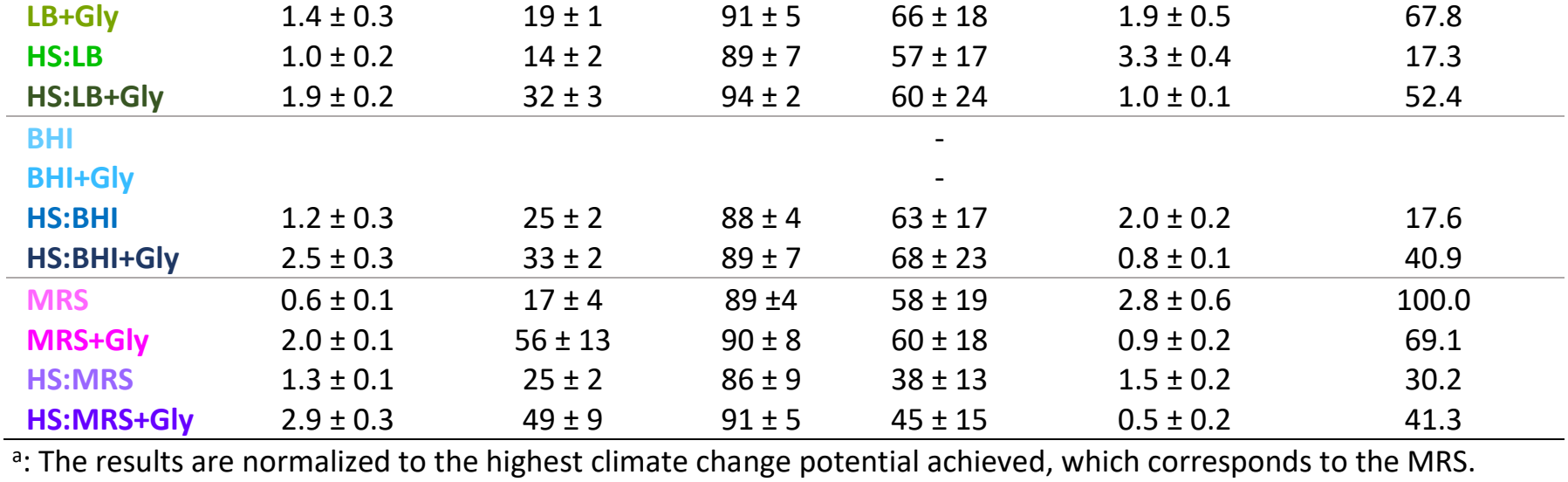
Summary of the main characterization parameters of the BC materials produced in different media compositions.

|  | **Yield<br>[mg<sub>BC</sub>/mL]** | **Film Thickness<br>[µm]** | **CrI<br>[%]** | **Fibre width<br>[nm]** | **Transparency<br>[%/µm]** | **Relative climate change potential [%]<sup>a</sup>** |
|---|---|---|---|---|---|---|
| **HS** | 0.7 ± 0.2 | 14 ± 1 | 91 ± 3 | 64 ± 19 | 2.7 ± 0.3 | 27.9 |
| **HS+Gly** | 1.0 ± 0.1 | 21 ± 2 | 92 ± 4 | 65 ± 22 | 1.9 ±0.2 | 99.7 |
| **LB** |  |  |  | - |  |  |
| **LB+Gly** | 1.4 ± 0.3 | 19 ± 1 | 91 ± 5 | 66 ± 18 | 1.9 ± 0.5 | 67.8 |
| **HS:LB** | 1.0 ± 0.2 | 14 ± 2 | 89 ± 7 | 57 ± 17 | 3.3 ± 0.4 | 17.3 |
| **HS:LB+Gly** | 1.9 ± 0.2 | 32 ± 3 | 94 ± 2 | 60 ± 24 | 1.0 ± 0.1 | 52.4 |
| **BHI** |  |  |  | - |  |  |
| **BHI+Gly** |  |  |  | - |  |  |
| **HS:BHI** | 1.2 ± 0.3 | 25 ± 2 | 88 ± 4 | 63 ± 17 | 2.0 ± 0.2 | 17.6 |
| **HS:BHI+Gly** | 2.5 ± 0.3 | 33 ± 2 | 89 ± 7 | 68 ± 23 | 0.8 ± 0.1 | 40.9 |
| **MRS** | 0.6 ± 0.1 | 17 ± 4 | 89 ±4 | 58 ± 19 | 2.8 ± 0.6 | 100.0 |
| **MRS+Gly** | 2.0 ± 0.1 | 56 ± 13 | 90 ± 8 | 60 ± 18 | 0.9 ± 0.2 | 69.1 |
| **HS:MRS** | 1.3 ± 0.1 | 25 ± 2 | 86 ± 9 | 38 ± 13 | 1.5 ± 0.2 | 30.2 |
| **HS:MRS+Gly** | 2.9 ± 0.3 | 49 ± 9 | 91 ± 5 | 45 ± 15 | 0.5 ± 0.2 | 41.3 |

<sup>a</sup>: The results are normalized to the highest climate change potential achieved, which corresponds to the MRS.

Regarding the combination of media used, cultures with HS/MRS yielded the highest results, followed by those with BHI, and finally by those with LB. Combined media always produced higher BC yield than single media cultures (LB, BHI and MRS). Interestingly, when using HS without glucose but supplemented with 5 % Gly, BC production was impaired (**Figure S2**).

A typical yield might show considerable variability across reporting laboratories, ranging from 0.5 to 3 mg/mL in static conditions over one week. Moreover, some publications may have overlooked quantifying CFU/mL at the beginning of the incubation, and generally use a fixed inoculation volume (typically 5-10 % v/v of pre-culture) without standardizing the inoculum density using CFU or optical density (OD_600_), which complicates direct comparisons and protocol standardization. In our study, we controlled the *K. xylinus* inoculum concentration by quantifying CFU/mL. Although the initial yield obtained with only HS medium was lower than some reported values, the fourfold increase achieved in this study (HS:MRS + Gly) is very substantial.

The thickness of oven-dried films (**Figure S3,** **Table 1**) was measured with a vernier caliper. BC produced in pure HS has a thickness of 14 ± 1 μm, which increases to 20 ± 2 μm upon addition of Gly. BC produced under the highest yield conditions, HS:BHI+Gly and HS:MRS+Gly, have thicknesses of 33 ± 2 μm and 50 ± 6 μm, respectively. As expected, a correlation is observed between the yield and the thickness of the dry material. BC’s higher production yield could be associated with various reasons, such as the number of active BC-producing bacteria cells, the upregulation of the metabolic pathways related to BC biosynthesis, media pH, or the content of accessible carbon sources that can be metabolised into cellulose.^41,42^ Bacterial viability was assessed by CFU counting after the BC production and compared to the initial bacterial concentration. After the BC production, the total concentration of *K. xylinus* was estimated as the sum of *K. xylinus* in the culture media plus the *K. xylinus* within the BC material, extracted after BC was digested with cellulase (**Figure 1D**). It could be observed that, in the case of LB+Gly and BHI+Gly, when BC was not produced, *K. xylinus* did not proliferate, potentially entering a dormant state due to unfavourable conditions.^43^ Moreover, *K. xylinus* was not viable in pure BHI media. In the remaining conditions, bacterial proliferation was higher in media containing Gly.

Following BC production, glucose and Gly consumption were quantified (**Table S2**). The initial concentration of glucose was found to be approximately 20 g/L in HS, HS+Gly, HS:MRS and HS:MRS+Gly conditions, and 10 g/L in HS:LB, HS:LB+Gly, HS:BHI and HS:BHI+Gly. In the later media, the initial glucose concentration was exclusively attributed to HS component, confirming the absence of glucose in LB and BHI media. For MRS and MRS+Gly an initial glucose concentration of 17 ± 1 g/L and 16 ± 2 g/L was estimated.

For all conditions in which BC production was observed, glucose consumption was nearly complete (> 98 %). Moreover, the glucose conversion efficiency (expressed as the mass of BC produced per mass of glucose consumed) was found to be always higher when Gly was added. Regarding Gly´s consumption, it is higher in simple media components (HS+Gly, LB+Gly and MRS+Gly) compared with combined media (HS:LB+Gly and HS:MRS+Gly). There is not positive correlation between consumed Gly and resulting BC yield (**Figure S4**), suggesting that Gly does not act exclusively as a precursor for BC biosynthesis.

Next, the culture medium’s pH was monitored after 7 days of incubation as an indirect way to study whether Gly was used as a carbon source for BC production (**Figure 1E**). When solely glucose is employed for BC production, gluconic acid is metabolically produced, lowering the medium’s pH.^11,44^ However, when the primary carbon source is Gly, the metabolic pathway employed by *K. xylinus* does not involve the formation of acidic species.^37^ Thereby, upon addition of Gly, a smaller pH decrease should be measured after 7 days of incubation if it is used as BC precursor. The initial pH of the bacterial cultures ranged from 6.3 to 7.1. After 7 days of incubation, all conditions in which BC was produced exhibited lower pH values, attributed to the production of acidic species by *K. xylinus* during BC biosynthesis. No significant difference was observed between the final pH of HS (3.4 ± 0.1) and HS+Gly (3.3 ± 0.2) conditions. However, for the HS:LB and HS:LB+Gly samples, the final pH values were 6.0 ± 0.2 and 3.6 ± 0.1, respectively. The more acidic pH of the bacterial culture containing Gly is not in accordance with the metabolic pathway that employs Gly for the production of BC.^37^ This discrepancy is also observed in HS:BHI, HS:BHI+Gly, HS:MRS and HS:MRS+Gly cultures. Besides serving as a substrate for BC production, bacterial cells can also utilize Gly as an energy source.^19,45,46^ Therefore, based on the obtained results, we propose that glucose is the preferred carbon source for BC production over Gly, and that the addition of glycerol enhances the flux of the energy metabolic pathways. In fact, when employed HS without glucose no change in pH and bacterial growth (**Figure S2B,C**) was observed after 7 days of incubation, supporting the hypothesis that glucose is crucial for the proliferation, and BC production by *K. xylinus*. Although these observations provide a tentative mechanistic explanation, additional specific experiments will be necessary for an uncontested verification.

Furthermore, MRS and BHI media also contain higher concentrations of nitrogen-containing compounds (**Table S1**), which could boost BC production, as previously described.^47,48^

### 3.2. Physicochemical properties of produced BC films

As-obtained BC films were thoroughly characterized. Firstly, the crystallinity of the samples was evaluated by X-Ray Diffraction (XRD) using oven-dried films (**Figure 2A**). The depicted diffractograms are representative of three independent films. The BC majority comprises one crystalline form; cellulose I (with the Iα allomorph).^49,50^ The diffraction peak at 14.6 ± 0.2 ° (mean value of all samples and replicates) was assigned to the (100) plane of cellulose Iα. The peak at 16.8 ± 0.3 ° was attributed to the (101) plane and the peak centred at 22.7 ± 0.1 ° was attributed to the (110) of cellulose Iα. The crystallinity Index (CrI) values were determined using the Segal method^30^ (see 2.2.6 section) and summarised in **Table 1**. All samples present similar CrI between 88 % and 91 %, indicating that the incubation medium has a minor effect on the overall crystallinity of the final material. Similarly, the positions of the diffraction peaks centred at 14.6° and 22.7° do not vary between samples. Interestingly, we observed a difference in the intensity ratio between those peaks in samples produced in HS:LB, HS:BHI and MRS in the presence and absence of Gly. Those samples display a higher intensity in the diffraction peak centred at 22.7° than in the one centred at 14.6 ° (**Table S4**). A plausible reason associated with the preferential orientation of the (110)_Iα_ plane in the film surface.^51,52^ Scanning Electron Microscopy (SEM) was employed to study BC fibre width distribution (**Figure 2B,C**, **Table 1** **and Figure S5**). BC produced in standard HS media presented an average fibre width of 60 ± 19 nm (N = 3, n = 100). Upon Gly addition, fibre width did not change (65 ± 22 nm). Most of the analysed samples did not display any significant change in fibre width compared with conventional conditions (**Figure 2.C**). Interestingly, BC produced in HS:MRS and HS:MRS+Gly media yielded thinner fibres of 38 ± 13 nm and 45 ± 15 nm, respectively.

**Figure 2.**
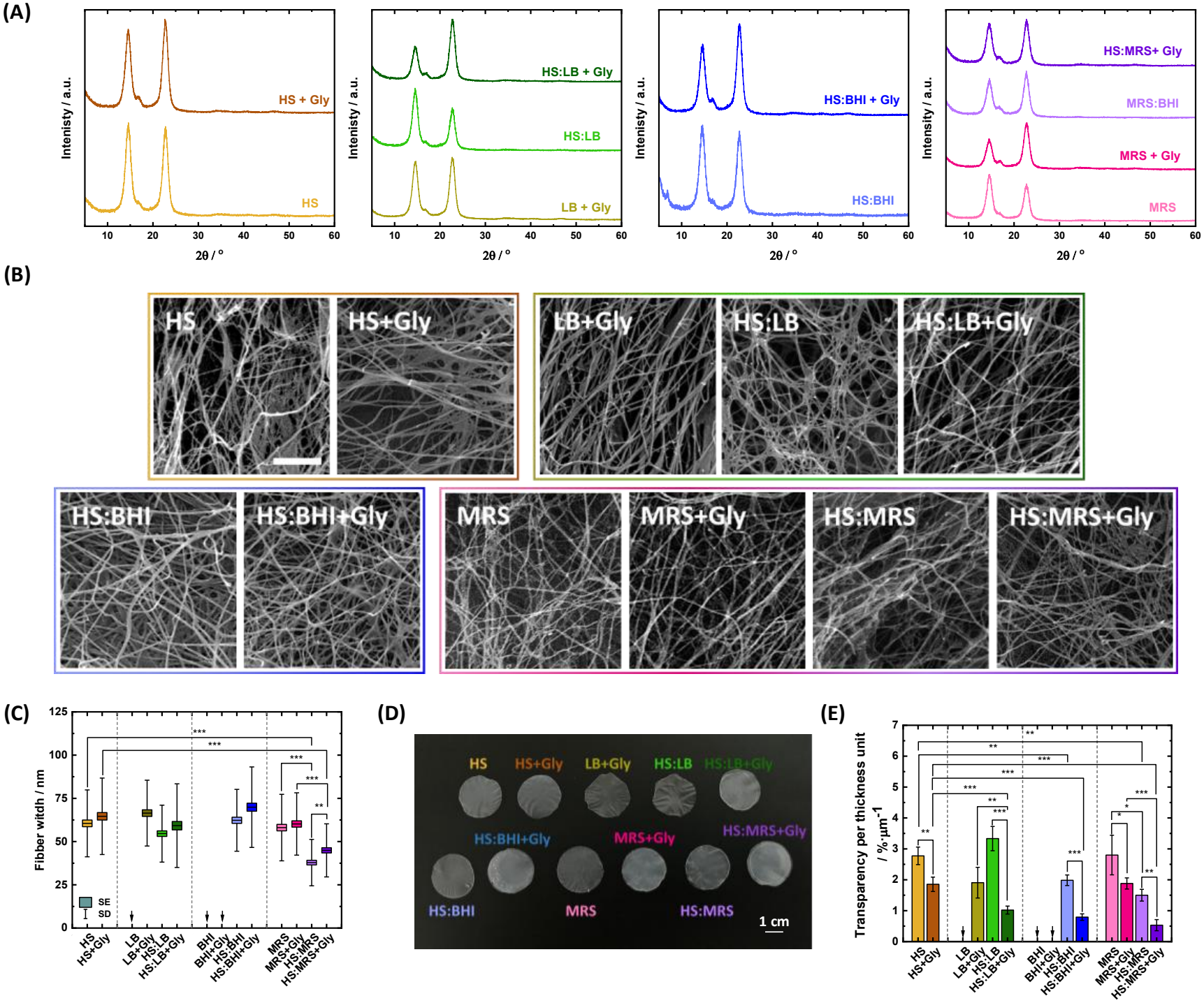
Physicochemical characterization of produced BC samples. Representative (A) X-Ray diffractograms and (B) SEM images of dry hydrogels. Scale bar represents 1 μm. (C) Determined fibre width distribution based on SEM images (N = 3, n = 100, SE: standard error, SD: standard deviation). (D) Image of oven-dried BC samples showing different transparencies and (E) calculated transparency per thickness unit (N = 3, n = 3).

Fourier Transform Infrared (FTIR) spectroscopy (**Figure S6**) of all samples revealed the characteristics O-H (3340 cm^-1^), C-H (2895 cm^-1^), C=O (1650 cm^-1^), C-O (1150 cm^-1^) and β-glycosidic linkage (1025 cm^-1^) vibrations of BC.^53^ No differences between samples were observed, as expected, since the incubation media should not influence the chemical composition of the final materials. Thermogravimetric analysis (TGA) of the samples (**Figure S7**) showed two main degradation steps in all samples, centred at *ca.* 325 °C and *ca.* 470 °C (all values are included in **Table S4**), in good agreement with the literature. Steps were associated with the backbone depolymerisation and total pyrolysis of the produced compounds, respectively.^54^ Interestingly, materials produced in HS:BHI+Gly and HS:MRS+Gly showed a third degradation step above 600 °C, possibly due to the pyrolysis of residual organic residues. Thereby, media composition and Gly supplementation did not affect the thermal stability of the produced samples.

Furthermore, the optical properties of the materials in their dry form were investigated by UV-Vis spectroscopy (**Figure S7A**, **Figure 2D**, **2F and** **Table 1**), as transparency can be a critical feature for optical devices, ocular prosthesis, and other applications.^55^ Film’s transparency was estimated based on the sample’s integrated transmittance within the visible range (380-750 nm) and normalised using the average thickness of the oven-dried materials (**Figure 2D,E**). When comparing the transparency per thickness unit in the visible range (**Figure 2E**), it is found that BC produced in HS media has a transparency of 2.8 ± 0.3 %/μm, which decreased to 1.8 ± 0.2 %/μm after media supplementation with Gly. Such a decrease is observed for all films produced in a culture medium containing Gly. On the contrary, the most transparent films are those produced in HS:LB culture medium. The rest of the materials produced in combined media exhibit lower transparency than those made with single-component medium. We examined how the average pore size of the materials affects their transparency (**Figure S7B**). We found that materials with larger pores are less transparent due to the higher light scattering. This relation is not observed in HS:MRS+Gly samples.

The remarkable water-holding ability of BC hydrogels is a crucial feature, specifically for its use in wound healing.^55–57^ Hence, the dehydration behaviour of the films was explored at 37 °C and 45 % RH (**Figure 3A**). Most of the materials were dried for 2 – 3 h. Films produced in the presence of Gly exhibited greater water-holding capacity than those produced in its absence. Gly has been reported to participate in the H-bonding network of BC, stabilizing the glucan chains and increasing water retention.^37,58^ Thicker samples (MRS containing conditions) also displayed slower dehydration kinetics than other films. Moreover, BC materials are excellent absorbents due to their high water adsorption capacity, making them ideal candidates for pollutant removal or catalysts.^59,60^ We determined the ability of oven-dried and freeze-dried BC materials to rehydrate for 2 days in PBS buffer (0.1 M, pH 7.4) at 37 °C, and we compared their weight with their initial wet weights (**Figure 3B,C**, **Figure S9-S11**). As expected, oven-dried materials recovered only 5 % - 15 % of their initial wet weight (**Figure S10**). Upon oven-drying, the collapse of the hydrogel results in a denser network of fibres that form bundles via hydrogen bonds, hindering the diffusion of water and the rehydration of the materials.^54^ Freeze-dried samples (**Figure S11**), however, recovered better their initial wet weight (30 – 90 %), as the three-dimensional network of the hydrogel is better preserved. The BC samples obtained in the presence of Gly showed a much-improved rehydration recovery than those synthesized in its absence, *i.e.*, up to a 16-fold rehydration % for HS:MR+Gly compared to HS:BHI, and HS:MRS. The presence of Gly within the glucan chains has been associated with an increase in the number of coordination sites available for water binding, enhancing water adsorption and retention.^61^

**Figure 3.**
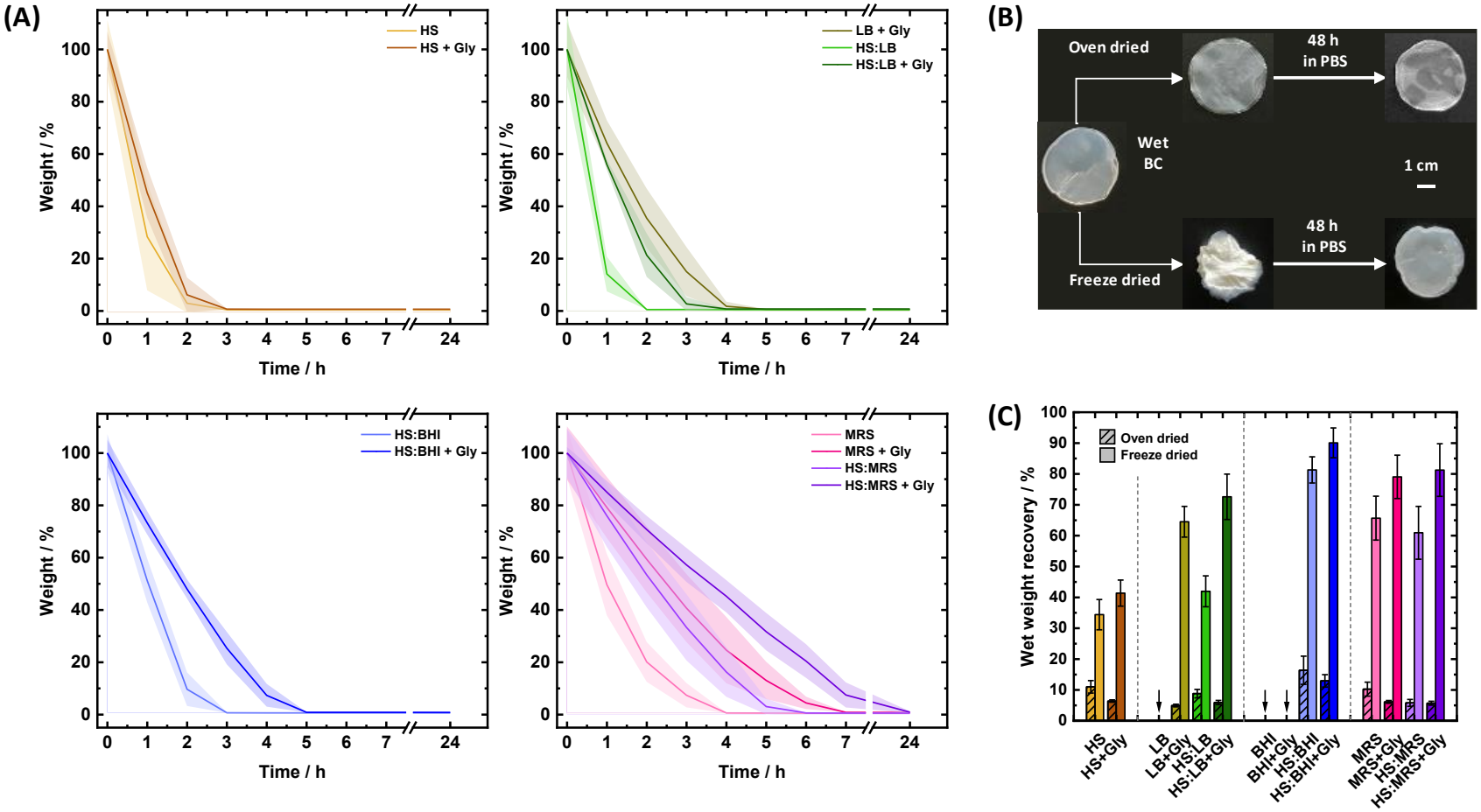
(A). Weight loss of BC samples obtained from different media compositions during the dehydration process at 37 °C and 45 % RH. (B) Scheme of the rehydration process from oven-dried and freeze-dried BC samples in PBS buffer (0.1 M, pH 7.4) and (C) % of weight recovery after 2 days of rehydration at 25 °C. (N = 3, n = 1)

### 3.3. Medium validation for the development of high-yield BC-based living materials containing *E. coli*

Finally, we validated our *K. xylinus* culture conditions by developing a LM *via* a co-culture approach. For that, we explored the co-culture of *E. coli* (K12) and *K. xylinus* in HS, HS:LB and HS:LB+Gly media. *K. xylinus* was incubated in those media for 4 days, then *E. coli* (5.5 ± 0.2 log(CFU/mL)) was added to the inoculum. The co-cultures were incubated at 30 °C for 3 days (**Figure 4A**) to yield BC@*E. coli*. The presence of *E. coli* did not affect the yield of BC compared with the control samples (grown in the absence of *E. coli*) (**Figure 4B**), highlighting the robustness of these conditions for developing LMs in concomitance with high BC yield. *E. coli* population was determined by cellulase digestion of BC film (**Figure 4C**). BC@*E. coli* produced in HS medium yielded the lowest *E. coli* incorporation (*ca*. 10^3^ CFU*_E. coli_*/mg), as expected, since HS is not an optimal growth medium for *E. coli*. By combining HS with LB, the population of *E. coli* increased up to *ca.* 10^8^ and 10^6^ CFU*_E. coli_*/mg in the films produced in HS:LB and HS:LB+Gly. The difference in *E. coli* incorporation between HS:LB and HS:LB+Gly can be explained by the final pH of the cultures. As seen in previous results (**Figure 1E**), the *K. xylinus* inoculum in HS:LB+Gly medium shifts the initial pH to more acidic values, thereby impairing *E. coli* growth compared with HS:LB.

**Figure 4.**
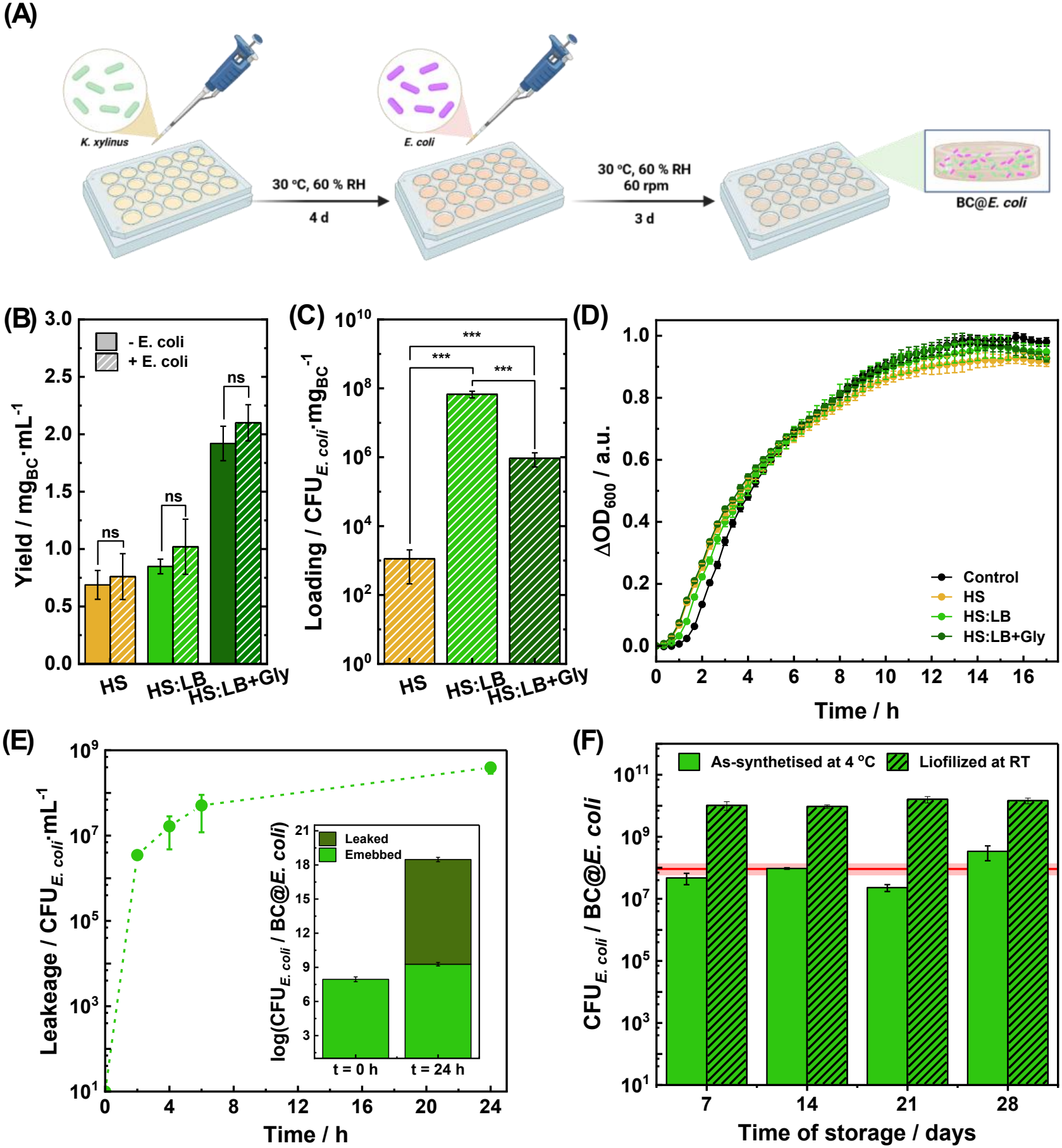
(A) Scheme of the production of *in-situ* E. coli-containing BC (BC@E. coli) in HS, HS:LB, and HS:LB+Gly media. (B) BC´s yield and (C) E. coli content in the BC@*E. coli* materials grown in the three media used. (D) Growing curve of *E. coli* (initial OD600 = 0.10 ± 0.1 in LB medium) isolated from the different BC@*E. coli* materials in the three media used at 37 °C. (E) Leakage of *E. coli* cells in PBS buffer (0.1 M, pH 7.4) from BC@*E. coli* materials (produced in HS:LB media combination) at room temperature and (insert) comparison between the initial *E. coli* content in BC@*E. coli* and the sum of quantified E. coli in the PBS buffer and BC@*E. coli* after 24 h in PBS buffer. (F) Quantification of *E. coli* content in BC@*E. coli* after storage under different conditions. The red line (average ± standard deviation) depicts the E. coli loading of as-synthetised BC@*E. coli*. The depicted data (averages ± standard deviation) are based on three biological replicates.

The proliferation capacity of *E. coli* cells was evaluated by growing them in LB medium at 37 °C for 18 h and comparing them with an *E. coli* inoculum that had not been subjected to the BC production conditions. The results (**Figure 4D**) revealed no significant differences between cultures, suggesting that the *in-situ* incorporation of *E. coli* within BC does not affect its ability to proliferate in standard conditions. This makes the strategy ideal for developing BC-LMs that yield both BC and co-cultured bacteria at high levels while maintaining their metabolic activity.

The fate of embedded microorganisms depends on the intended application of the composite. For instance, the release of microorganisms (and surface colonization) would be a crucial feature of those composites aimed at assisting microbiota recovery or displacing other pathogenic microorganisms from a tissue or area to be treated.^62^ On the contrary, if the composite is intended for use as a biocatalyst, retaining embedded microorganisms within the matrix would be preferred.^63,64^ As a proof of concept, we studied the presence of *E. coli* in as-produced BC@*E. coli* pellicle (using HS:LB) after 24 h immersion in PBS (0.1 M, pH 7.4, 5 mL) at room temperature. Simultaneously, the concentration of *E. coli* in the PBS supernatant was monitored over time (**Figure 4E**). The concentration of *E. coli* in PBS buffer rapidly increased after 2 h of incubation (*ca.* 4x10^6^ CFU*_E. coli_*/mL), then slowly increased to *ca*. 4x10^8^ CFU*_E. coli_*/mL after 24 h incubating in PBS. Furthermore, after 24 h of immersion a concentration of *ca.* 10^9^ CFU*_E.coli_*/mg was quantified inside the BC@*E. coli* pellicle. Interestingly, the sum of the *E. coli* released from the material and the concentration of *E. coli* within the BC reaches *ca*. 10^18^ CFU*_E.coli_*/mg; 11 orders of magnitudes higher (**Figure 4E** insert) compared with initial concentration within the matrix. The increase of *E. coli* was attributed to the remaining nutrients within the as-synthesised BC matrix, allowing bacterial growth in these experimental conditions. Although a release of *E. coli* was observed, its concentration within the BC remains stable. These results showcase the potential of the developed LM to act as a biofactory platform, allowing sustained bacterial growth and release, attractive properties in applications such as probiotic delivery,^62^ wound healing/infection prevention^65^ or environmental bioremediators.^66,67^

The long-term stability of a LM during storage is a critical determining its practical applicability, shelf life, and performance reproducibility. With that aim, we investigated the content of viable *E. coli* in the LM after storage under two different conditions. First, as-synthetised BC@*E. coli* pellicles in the incubation medium were stored at 4 °C and second, the pellicles were freeze-dried and stored at room temperature. The concentration of viable *E. coli* was determined by cellulase digestion weekly, over one month (**Figure 4F**). The cellulase digestion of fridge-stored samples was directly performed, while freeze-dried samples were rehydrated in LB media for 24 h at 37 °C before the digestion. The results showed no decrease in *E. coli* levels under both condition after 1 month of storage. The increase in the *E. coli* concentration in the freeze-dried samples, respect to quantified loading, was associated with the pre-digestion step, allowed bacterial growth. The fitness of *E. coli* cells after 28 days of storage under both conditions did not present any difference with respect to fresh *E. coli* cells, highlighting the suitability of both storage processes (**Figure S12**). Overall, these results prove the potential use of combining microbiological media to enhance the production and efficiency of BC-based LM.

### 3.5 Environmental impact determination of produced BC materials

An LCA was conducted to evaluate the influence of culture media on the environmental impacts of the resulting BC films. Firstly, our assessment focuses on the climate change impact category. To facilitate comparison, the results are presented as relative values. To note, no biogenic carbon credits are considered, as the BC films here developed are intended for applications with short-operating lifespans, such as wound dressings, tissue engineering, or textiles.^68^ HS+Gly and MRS cultures result in materials with the largest carbon footprint (**Figure 5A)**. In contrast, HS:LB and HS:BHI mediums are the most effective in producing BC with reduced greenhouse gas emissions (*cradle-to-gate* boundary). This result originates from the reduced dextrose utilization. Moreover, while these conditions do not produce the highest yields, HS:LB and HS:BHI offer acceptable yields of 1.0 ± 0.2 mg_BC_/mL and 1.2 ± 0.3 mg_BC_/mL, respectively. In this context, although our results demonstrate that the yield can be enhanced upon glycerol addition, this increase is insufficient to offset the increased environmental footprint caused by using more resources (glycerol, in this case). When comparing with literature data, our process results in considerably larger footprint absolute climate change potential values that range from 66.8 to 385.8 kg CO_2_-eq.kg^-1^ (**Figure S13**). This behaviour is explained by the fact that the process here developed is still at the early stage of implementation, where new media that may not be fully optimized regarding the upstream processing are utilized. This fact compares with the bacterial cellulose production using the acetic acid-producing bacterium, which renders a footprint of 13.5 kg CO_2_-eq.kg^-1^.^69^ Thus, the relevance of this data lies on the fact that it allows the identification of the most sustainable process, so it can be subsequently eco-designed and optimized.

**Figure 5.**
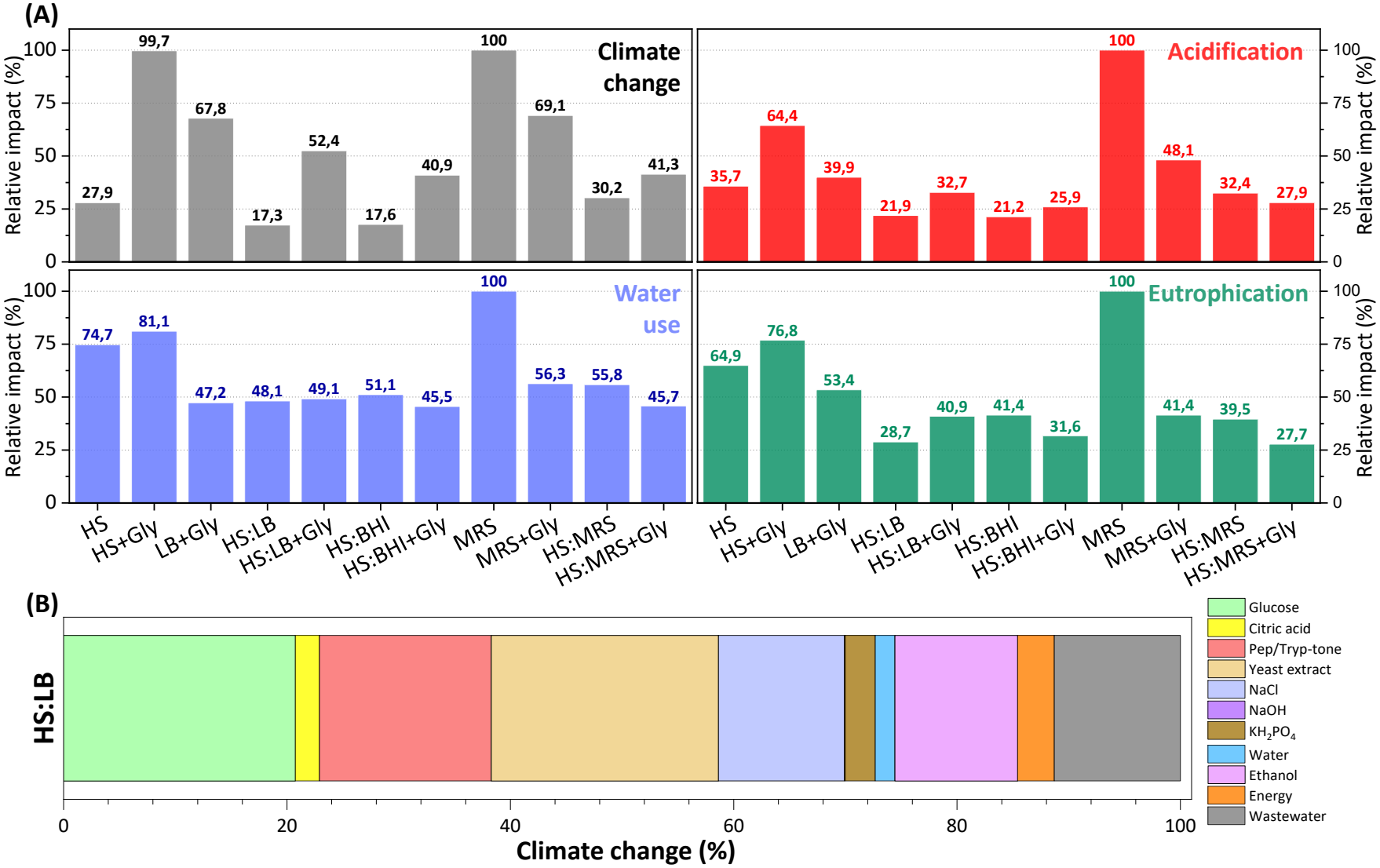
(A) Relative impacts of the BC films for the categories of climate change, acidification, water use and freshwater eutrophication. (B) Disaggregated climate change potential for the HS:LB film.

Besides, the uncertainty in greenhouse gas emissions was investigated through Monte Carlo simulations with 5000 iterations per process, where single-point estimates are replaced with probabilistic distributions.^70^ This is done by performing multiple iterations from defined input variance ranges for each input parameter. The results for the climate change potential category are provided in the form of a probability distribution in **Figure S13**, with the mean, standard deviation, and confidence intervals. The results support the data from **Figure 5A**, where the smaller carbon footprint is observed for HS:LB and HS:BHI. All the processes present standard deviation values below 5.5 %, indicating limited uncertainties in the applied models.^71^

For a better understanding of the environmental trade-offs, a matter of special relevance in emerging bio-based products ^72^, three additional impact categories in the light of the Environmental Footprint v3.1 impact assessment methodology have been explored. Despite the small variations, the results further confirm the trend observed with climate change, where the HS:LB and HS:MRS+Gly cases represent a good example of eco-design trade-offs often found when developing emerging bioproducts between environmental impacts and productivity.^73^ For industrial scale-up, lowest carbon footprint per batch is not the sole aspect that should be prioritized, as productivity is also a key factor determining the cost. Based on the present results and considering eco-design aspects, HS:LB and HS:BHI represent the more environmentally favorable starting point for scale-up, while HS:MRS+Gly (which would enable reduced reactor capacities and lower number of batches) would require further optimization in terms of medium input reduction so the enhanced BC yield is translated into lower environmental impacts.

To identify areas with the greatest environmental impact and suggest routes for future optimization through eco-design, particularly relevant during the early stages of product development ^29,74,75^, the disaggregated climate change of the medium with the lowest footprint (HS:LB) is reported (**Figure 5B**). Glucose and yeast consumption are the primary drivers in this impact category, with respective shares of 20.8% and 20.4%. Tryptone (15.4%), NaCl (11.3%), the treatment of waste from washing (11.3%), and the ethanol used during washing (11.0%) are also significant impact hotspots. In this context, replacing glucose by waste-derived sugars from fruit and vegetable waste ^76^, replacing tryptone and yeast extract N-sources by brewing by-products ^77^, or utilizing greener washing alternatives (e.g., mild bio-based acids) could be pursued to reduce the environmental impacts.

For future considerations, the industrial sourcing of the process inputs to replace analytical-grade reagents could potentially reduce the footprint of the developed process. For instance, glucose is here used as a virgin resource, which could be replaced by agro-industrial side-streams such as sugarcane molasses or corn steep liquor (and considered burden-free).^16^ Additional environmental improvements may originate from the implementation of closed-loop distillation for ethanol recovery, together with the continuous recirculation of NaOH streams. Finally, the energy consumption at industrial-scale will also be optimized, thus reducing the potential footprint of BC production.

Finally, the resulting BC yields, physicochemical characteristics of BC, and climate change impact for all culture media investigated are gathered in **Table 1**.

## 4. Conclusions

This work demonstrates that the combination of non-conventional microbiological media for BC production with HS not only enhances the final material yield but also provides a promising framework for the development of innovative functional LM.

First, we showed that BC pellicles produced by *K. xylinus* can grow using several microbiologically standardized media combinations. HS:BHI+Gly and HS:MRS+Gly combinations produced the highest BC yields. Furthermore, in the presence of Gly, higher BC yields, and greater cell proliferation were observed, suggesting that Gly serves as an energy source. Main physicochemical properties of the produced BC films were not affected by the new media investigated; however, certain features, such as decreased transparency and reduced water retention capacity, increased with Gly supplementation. The role of Gly as a plasticizer was associated with these changes.

A BC-based LM, BC@*E. coli*, where *E. coli* served as a model microorganism, was successfully obtained *via* a one-pot approach without compromising BC´s yield or *E. coli* viability. Incorporated *E. coli* was able to be released from the BC matrix, while still maintaining high concentration due to continuous proliferation. Furthermore, the viability of *E. coli* was confirmed after 1 month storage at 4 °C, or freeze-dried and kept at RT.

Finally, to assess environmental sustainability, a life cycle assessment of laboratory-scale BC production was conducted. Analysis of four impact categories indicated that the HS:LB route is the most sustainable approach, while optimizing glucose and yeast extract utilization is required for upscaling.

Overall, this work emphasizes the importance of integrating laboratory-scale synthesis with sustainability assessments to guide the development of biobased materials that minimize environmental impact, paving the way for scalable, functional LM.

## 5. Author contributions

G.W.M.: Conceptualization, investigation, methodology, writing-original draft; A.R.M.: Conceptualization, investigation, methodology, writing-original draft, writing-review and editing; MZ: Conceptualization, investigation, methodology, writing-original draft, writing─review and editing; S.D.P.: investigation, methodology; N.J.M.: investigation, methodology, writing─review and editing; E.L.: LCA analysis, writing─review and editing; N. K.: Investigation, methodology, writing─review and editing; P.G.: Funding, supervision, writing─review and editing; A.L.: Funding, supervision, writing─review and editing; A.R.: Conceptualization, validation, funding, supervision, writing-original draft, writing─review and editing.

## Acknowledgment

This work was supported by PID2024-157637OB-I00 and PDC2023-145826-I00 projects, the “Severo Ochoa” Programme for the Center of Excellence in R&D (CEX2023001263-S) funded by MICIV/AEI/10.13039/501100011033 and cofounded by the EU through FSE+. A.L., and A.R. participated in the Spanish National Research Council (CSIC) interdisciplinary SusPlast, Conexion Nanomedicina del CSIC and EPNOE Network. G.W.M. and A.R. acknowledge funding from the European Union’s Horizon Europe research and innovation program under the Marie Skłodowska-Curie (grant agreement No 10181337). M.Z. acknowledges support from the Ramón y Cajal Programme (RYC2024-048288-I). A.R.M. acknowledges support from the Juan de la Cierva Programme (JDC2025-057406-I). The authors are grateful for the financial support of the Basque Government (Convocatoria de ayudas para apoyar las actividades de grupos de investigación del sistema universitario vasco, IT1794-26). N.K. is financially supported by the LEO foundation (grant LF-VR-24-201017). The authors acknowledge the use of Biorender.com. Finally, the authors express their gratitude to the technical services of ICMAB (SEM, Thermal Analysis Laboratory, X-ray Diffraction Laboratory, and Soft Matter Unit/Unit 6 of the ICTS “NANBIOSIS). This work is part of the G.W.M. and N.J.M. doctoral thesis, carried out within the Materials Science and Biotechnology PhD Programs, respectively, at the Autonomous University of Barcelona (UAB).

## 6. Data availability

All data can be made available upon request.

