## Supplementary Information for "Repurposing Conventional Microbiological Media to Broaden Bacterial Cellulose Landscape Uses"

Corresponding authors: arodriguez4@icmab.es, mzeng@icmab.es

**Figure S 1**. BC yield from HS cultures with different supplementations of Gly (%, v/v).
(N = 3, n = 6)

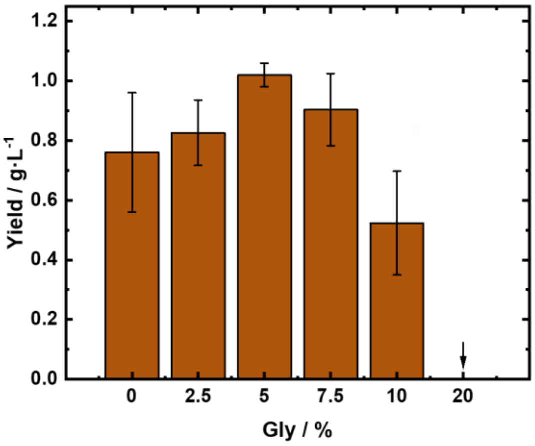


**Figure S 2.** (A) Representative picture of *K. xylinus* incubated in HS media without glucose and supplemented with 5 % Gly (v/v) , and (B) pH change at 0 days and 7 days incubation at 30 $^{o}C$ and 60 % RH, (C) bacterial concentration in incubation media after 7 data. Depicted line represents the initial bacterial concentration. Depicted data (average ± standard deviation) are based on three biological replicas (N = 3, n = 3). Scale bar in (A) represents 1 cm.

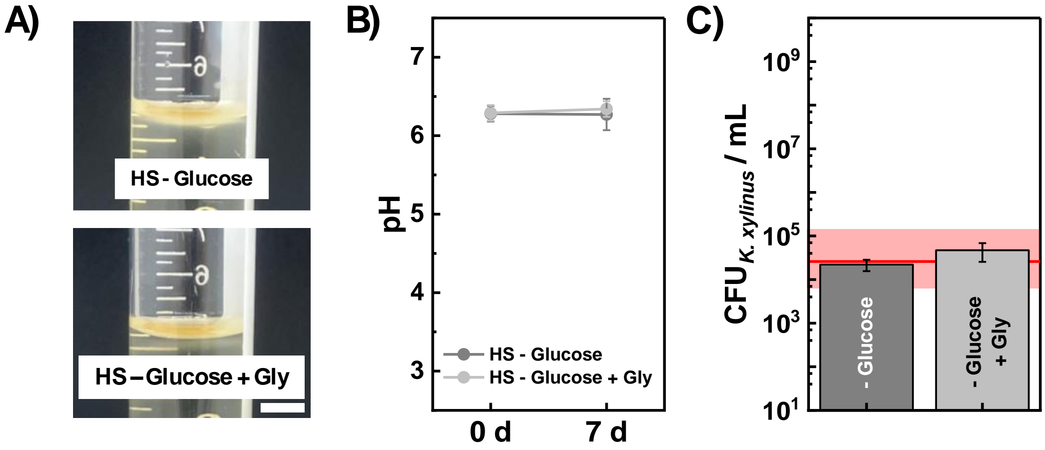

**Figure S 3**. Thickness of the oven-dried BC samples obtained from different media compositions. (N = 3, n = 3)

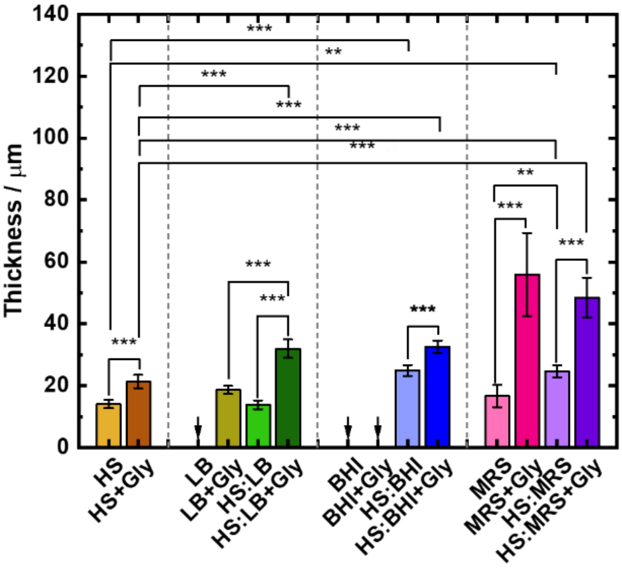

**Table S 1**. Composition of the explored media (g/L). * Accessible carbon has been determined based on the concentration of dextrose and glycerol (Gly).

| | HS | HS+Gly | LB | LB+Gly | HS:LB | HS:LB+Gly | BHI | BHI+Gly | HS:BHI | HS:BHI+Gly | MRS | MRS+Gly | HS:MRS | HS:MRS+Gly |
|---|---|---|---|---|---|---|---|---|---|---|---|---|---|---|
| **Dextrose** | 20 | 20 | | | 10 | 10 | 2 | 2 | 11 | 11 | 20 | 20 | 20 | 20 |
| **Citrate** | 1,2 | 1,2 | | | 0,6 | 0,6 | | | 0,6 | 0,6 | 0,5 | 0,5 | 0,8 | 0,8 |
| **Glycerol** | | 63 | | 63 | | 63 | | 63 | | 63 | | 63 | | 63 |
| **Acetate** | | | | | | | | | | | 2,2 | 2,2 | 1,1 | 1,1 |
| **Peptone** (10,0 % N) | 5 | 5 | | | 2,5 | 2,5 | 10 | 10 | 7,5 | 7,5 | 10 | 10 | 7,5 | 7,5 |
| **Tryptone** (13,31 % N) | | | 10 | 10 | 5 | 5 | | | | | | | | |
| **Yeast extract** (11,1 % N) | 5 | 5 | 5 | 5 | 5 | 5 | | | 2,5 | 2,5 | 4 | 4 | 4,5 | 4,5 |
| **NaCl** | | | 5 | 5 | 2,5 | 2,5 | 5 | 5 | 2,5 | 2,5 | | | | |
| **NaOH** | | | 0,08 | 0,08 | 0,04 | 0,04 | | | | | | | | |
| $HPO_4^{2-}$ | | | | | | | 1,4 | 1,4 | 0,7 | 0,7 | 1,1 | 1,1 | 0,6 | 0,6 |
| $H_2PO_4^{-}$ | 1,96 | 1,96 | | | 0,98 | 0,98 | | | 0,98 | 0,98 | | | 0,98 | 0,98 |
| $SO_4^{2-}$ | | | | | | | | | | | 0,9 | 0,9 | 0,45 | 0,45 |
| $NH_4^{+}$ | | | | | | | | | | | 0,15 | 0,15 | 0,08 | 0,08 |
| **Sorbitol monoleate** | | | | | | | | | | | 1 | 1 | 0,5 | 0,5 |
| **BHI extract** | | | | | | | 12,5 | 12,5 | 6,2 | 6,2 | | | | |
| **Meat extract** | | | | | | | | | | | 8 | 8 | 4 | 4 |
| **Accessible carbon*** | **8,45** | **33,08** | **0** | **24,62** | **4,23** | **28,85** | **0,80** | **25,42** | **4,62** | **29,25** | **8,18** | **32,81** | **8,30** | **32,92** |
| **Nitrogen content** | **1,06** | **1,06** | **1,89** | **1,89** | **1,47** | **1,47** | **1,00** | **1,00** | **1,03** | **1,03** | **2,27** | **2,27** | **1,66** | **1,66** |

**Table S2.** Initial glucose concentration, glucose and glycerol consumption during the BC biosynthesis, and glucose conversion efficiency determined by colorimetric assays. Depicted data (average standard deviation) are based on three biological replicates (N = 3, n = 3).

| | Initial glucose concentration (g/L) | Glucose consumption (%) | Glycerol consumption (%) | Glucose conversion efficiency ($mg_{BC}/g_{Glucose}$) |
| --- | --- | --- | --- | --- |
| **HS** | 19 ± 1 | 99 ± 1 | - | 35 ± 2 |
| **HS+Gly** | 19 ± 1 | 99 ± 1 | 35 ± 10 | 52 ± 5 |
| **LB** | - | - | - | - |
| **LB+Gly** | -* | - | 18 ± 11 | - |
| **HS:LB** | 10 ± 1 | 99 ± 1 | - | 95 ± 1 |
| **HS:LB+Gly** | 10 ± 1 | 99 ± 1 | 9 ± 5 | 191 ± 7 |
| **BHI** | - | - | - | - |
| **BHI+Gly** | - | - | - | - |
| **HS:BHI** | 10 ± 2 | 99 ± 1 | - | 114 ± 6 |
| **HS:BHI+Gly** | 10 ± 1 | 98 ± 2 | 15 ± 9 | 247 ± 3 |
| **MRS** | 17 ± 1 | 99 ± 1 | - | 35 ± 1 |
| **MRS+Gly** | 16 ± 2 | 99 ± 1 | 29 ± 9 | 124 ± 5 |
| **HS:MRS** | 18 ± 1 | 99 ± 1 | - | 71 ± 3 |
| **HS:MRS+Gly** | 18 ± 2 | 98 ± 2 | 11 ± 7 | 166 ± 2 |

* Glucose concentration of 0.006 ± 0.001 g/L was estimated for LB+Gly condition. It falls close to the LOD of the methodology (0.005 g/L) and it is substantially lower compared with the rest of conditions. Therefore, it was omitted from the table for clarity.

**Figure S4.** Correlation between obtained BC yield and Gly consumption. Depicted data (average ± standard deviation) are based on three biological replicates (N =3 and n = 6 for BC yield calculations and n = 3 for Gly consumption).

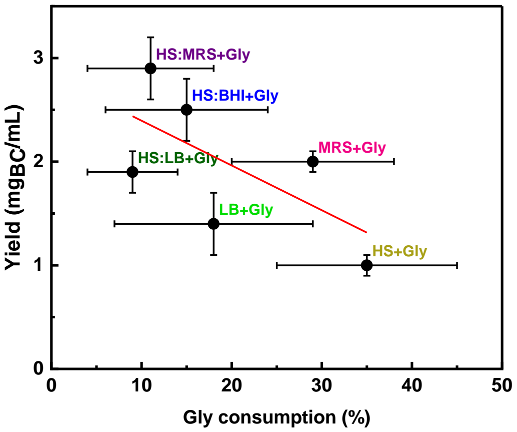

**Figure S 5**. Fibre width distribution based on SEM images measurements (N = 3, n = 100)

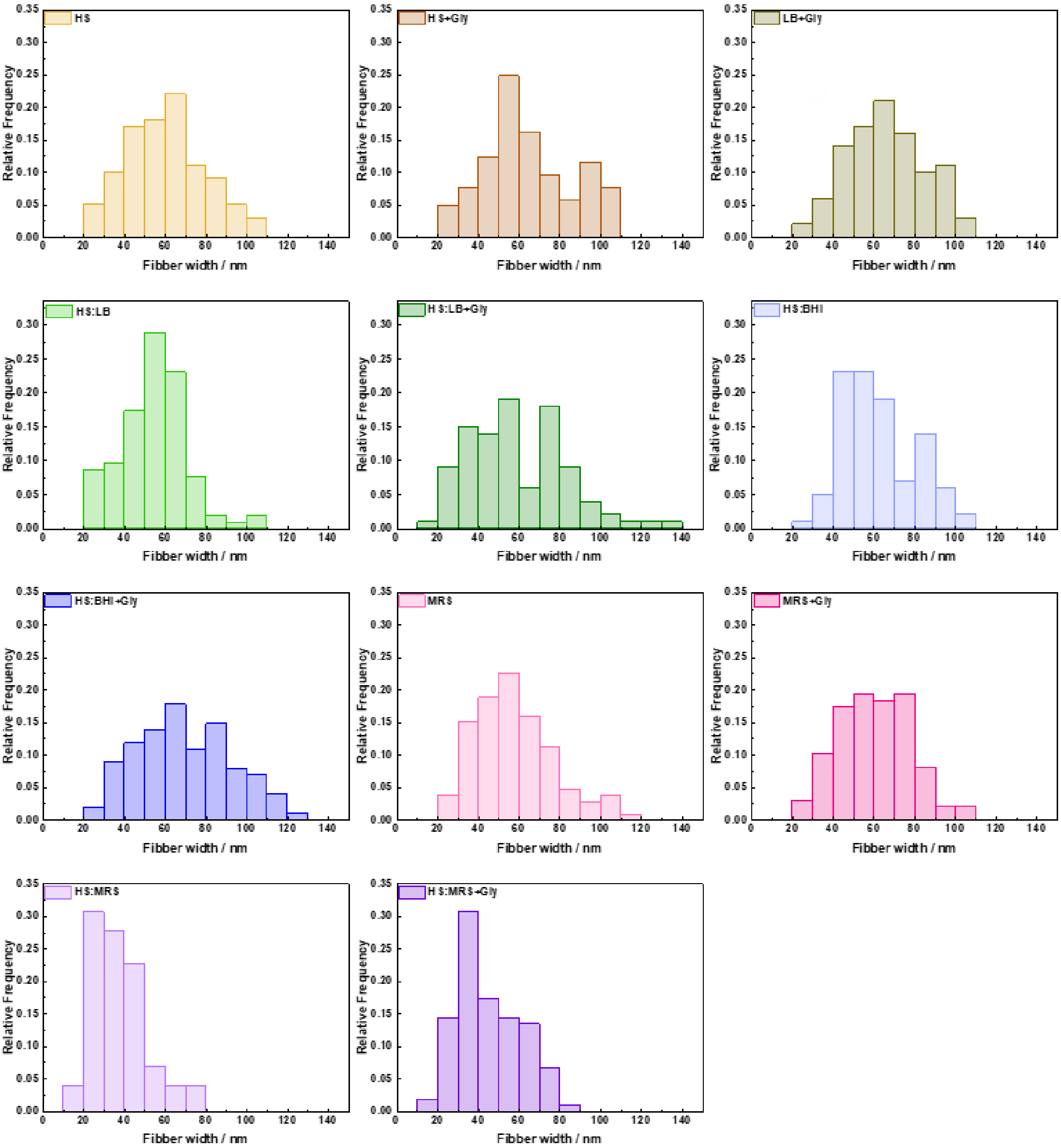

**Table S 3**. Top surface porosity ($\Phi_S$), surface pore size ($Ø_S$) and total porosity ($\Phi_T$) determination of BC produced in different media composition based on the SEM images. (N = 3, n = 1)

| | | | $\Phi_T$(%) | |
|---|---|---|---|---|
| | **$\Phi_S$ (%)** | **$Ø_S$ (nm)** | **Oven-dried** | **Freeze-dried** |
| **HS** | 36 ± 6 | 12 ± 1 | 96.4 ± 0.5 | 98.8 ± 0.1 |
| **HS+Gly** | 39 ± 6 | 19 ± 4 | 93.8 ± 0.6 | 99.0 ± 0.1 |
| **LB** | - | - | - | - |
| **LB+Gly** | 34 ± 2 | 8 ± 2 | 95.2 ±1.7 | 99.3 ± 0.1 |
| **HS:LB** | 34 ± 2 | 8 ± 1 | 97.0 ± 0.4 | 99.2 ± 0.1 |
| **HS:LB+Gly** | 30 ± 9 | 25 ± 12 | 89.9 ± 1.6 | 99.2 ± 0.2 |
| **BHI** | - | - | - | - |
| **BHI+Gly** | - | - | - | - |
| **HS:BHI** | 57 ± 4 | 15 ± 3 | 92.4 ± 0.1 | 98.7 ± 0.1 |
| **HS:BHI+Gly** | 40 ± 2 | 19 ± 6 | 90.0 ± 0.5 | 99.0 ± 0.1 |
| **MRS** | 33 ± 2 | 6 ± 1 | 96.1 ± 1.3 | 99.2 ± 0.3 |
| **MRS+Gly** | 26 ± 1 | 7 ± 3 | 87.3 ± 0.7 | 98.9 ± 0.2 |
| **HS:MRS** | 31 ± 1 | 5 ± 2 | 90.5 ± 0.5 | 99.1 ± 0.2 |
| **HS:MRS+Gly** | 43 ± 1 | 10 ± 2 | 88.6 ± 1.6 | 99.3 ± 0.1 |

**Figure S 6**. Average FT-IR spectra of oven-dried BC-samples obtained from different media compositions (N = 3, n = 1). The main vibrations of BC are indicated in the first graph

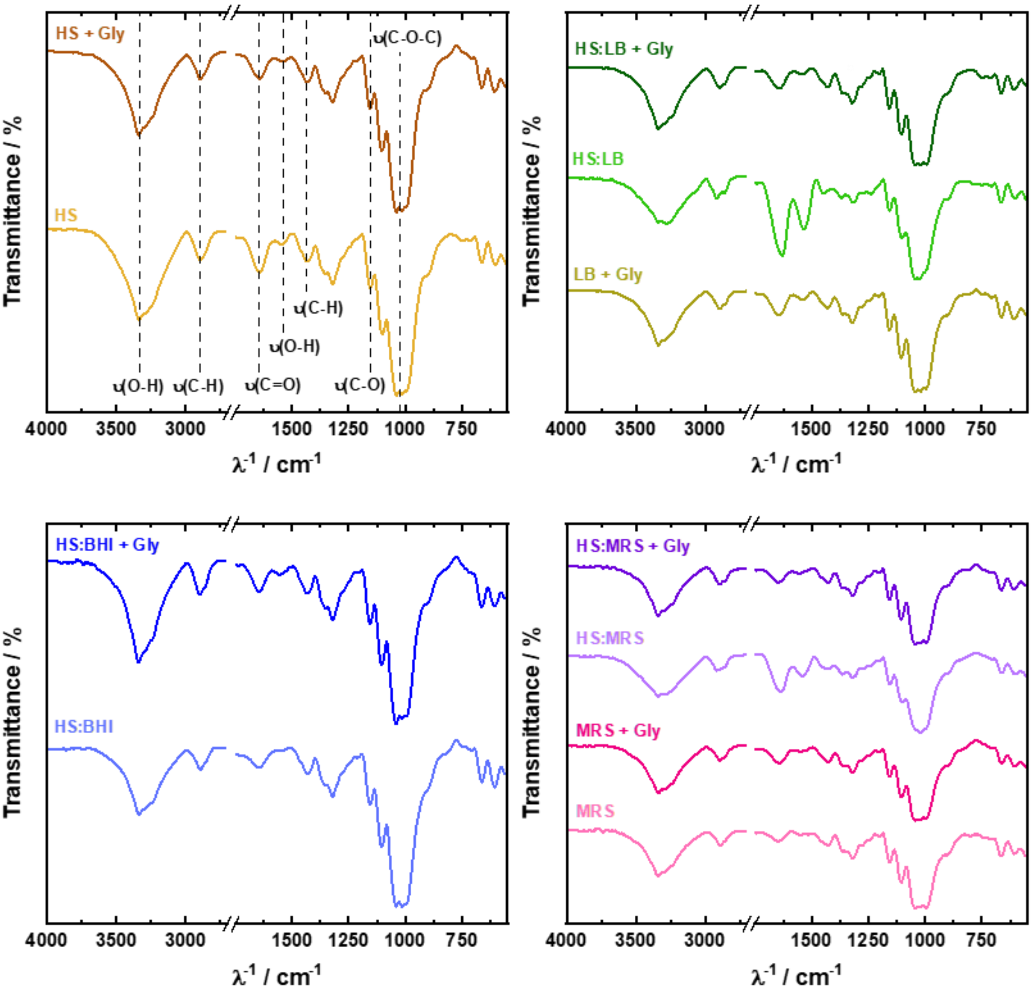


**Table S 4**. Crystallinity Index (CrI) and the ratio between the area under the two main diffraction peaks from the XRD data of all samples. (N = 3, n = 3)

| | CrI (%) | $I(2\theta = 14.6^{o})/I(2\theta = 22.7^{o})$ |
|---|---|---|
| **HS** | 0.91 ± 0.03 | 0.94 ± 0.03 |
| **HS+Gly** | 0.92 ± 0.04 | 1.02 ± 0.02 |
| **LB** | - | - |
| **LB+Gly** | 0.91 ± 0.05 | 1.02 ± 0.05 |
| **HS:LB** | 0.86 ± 0.07 | 0.66 ± 0.02 |
| **HS:LB+Gly** | 0.94 ± 0.02 | 1.55 ± 0.04 |
| **BHI** | - | - |
| **BHI+Gly** | - | - |
| **HS:BHI** | 0.88 ± 0.04 | 0.89 ± 0.04 |
| **HS:BHI+Gly** | 0.89 ± 0.07 | 1.21 ± 0.02 |
| **MRS** | 0.89 ± 0.04 | 0.75 ± 0.04 |
| **MRS+Gly** | 0.90 ± 0.08 | 1.37 ± 0.05 |
| **HS:MRS** | 0.86 ± 0.09 | 1.08 ± 0.02 |
| **HS:MRS+Gly** | 0.91 ± 0.05 | 1.01 ± 0.06 |

**Figure S 7**. Thermogravimetric analysis (TGA) of the BC obtained in media with different compositions. Samples were heated at 10 $^{o}C$/min from 30 $^{o}C$ to 800 $^{o}C$ under air ($O_2/N_2$) atmosphere. (N =1, n =1)

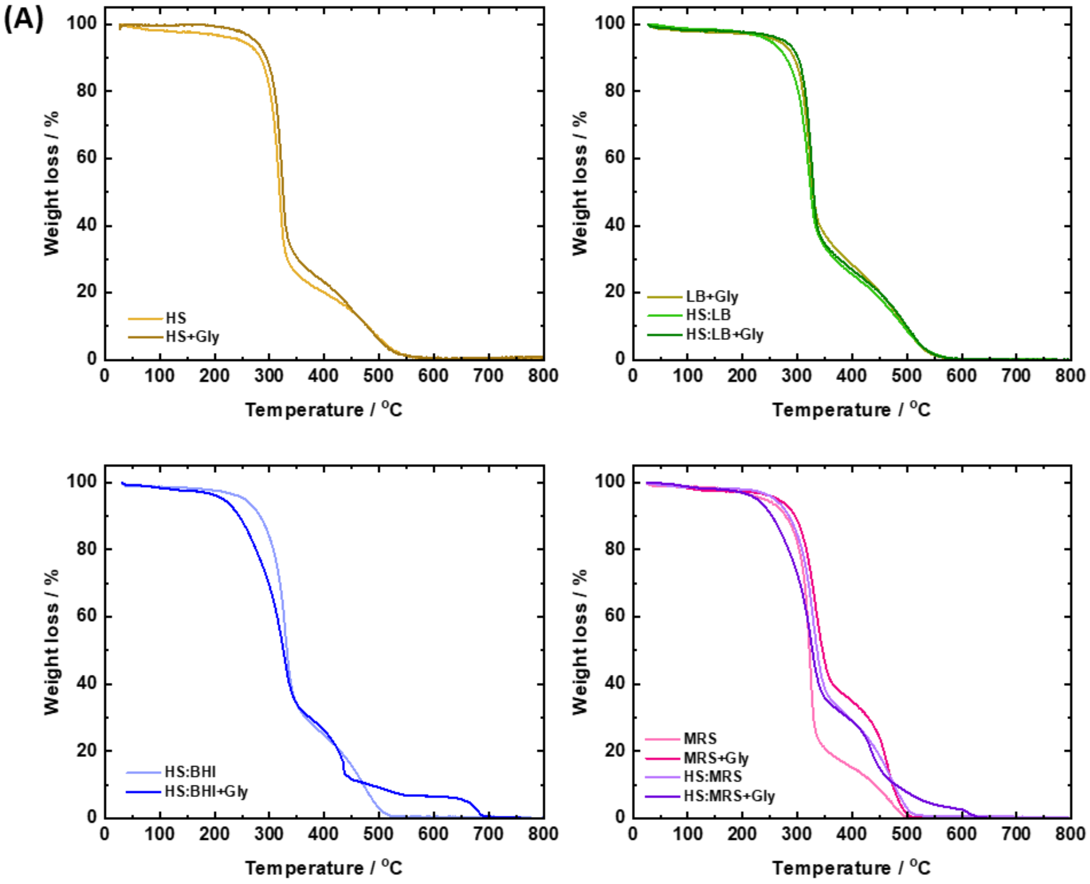

**Table S 5.** Summary of the thermal degradation steps of BC samples produced in different media compositions.

| | **Thermal degradation step temperature / $^{o}$C (weight loss in step / %)** | | |
|---|---|---|---|
| **HS** | 329 (70.2) | 460 (23.0) | |
| **HS+Gly** | 329 (72.1) | 449 (22.5) | |
| **LB** | | - | |
| **LB+Gly** | 346 (61.2) | 470 (34.7) | |
| **HS:LB** | 330 (65.2) | 465 (30.9) | |
| **HS:LB+Gly** | 342 (64.6) | 492 (32.3) | |
| **BHI** | | - | |
| **BHI+Gly** | | - | |
| **HS:BHI** | 338 (64.7) | 475 (32.8) | |
| **HS:BHI+Gly** | 334 (63.7) | 504 (24.9) | 680 (6.4) |
| **MRS** | 331 (66.4) | 467 (31.5) | |
| **MRS+Gly** | 333 (56.6) | 467 (38.9) | |
| **HS:MRS** | 328 (63.6) | 473 (34.3) | |
| **HS:MRS+Gly** | 320 (62.3) | 434 (24.5) | 610 (8.3) |

**Figure S 8**. (A) Transmittance spectra of oven-dried BC samples obtained from different media compositions. (N = 3 , n =3). (B) Relationship between the determined transparency and average pore size of BC samples.

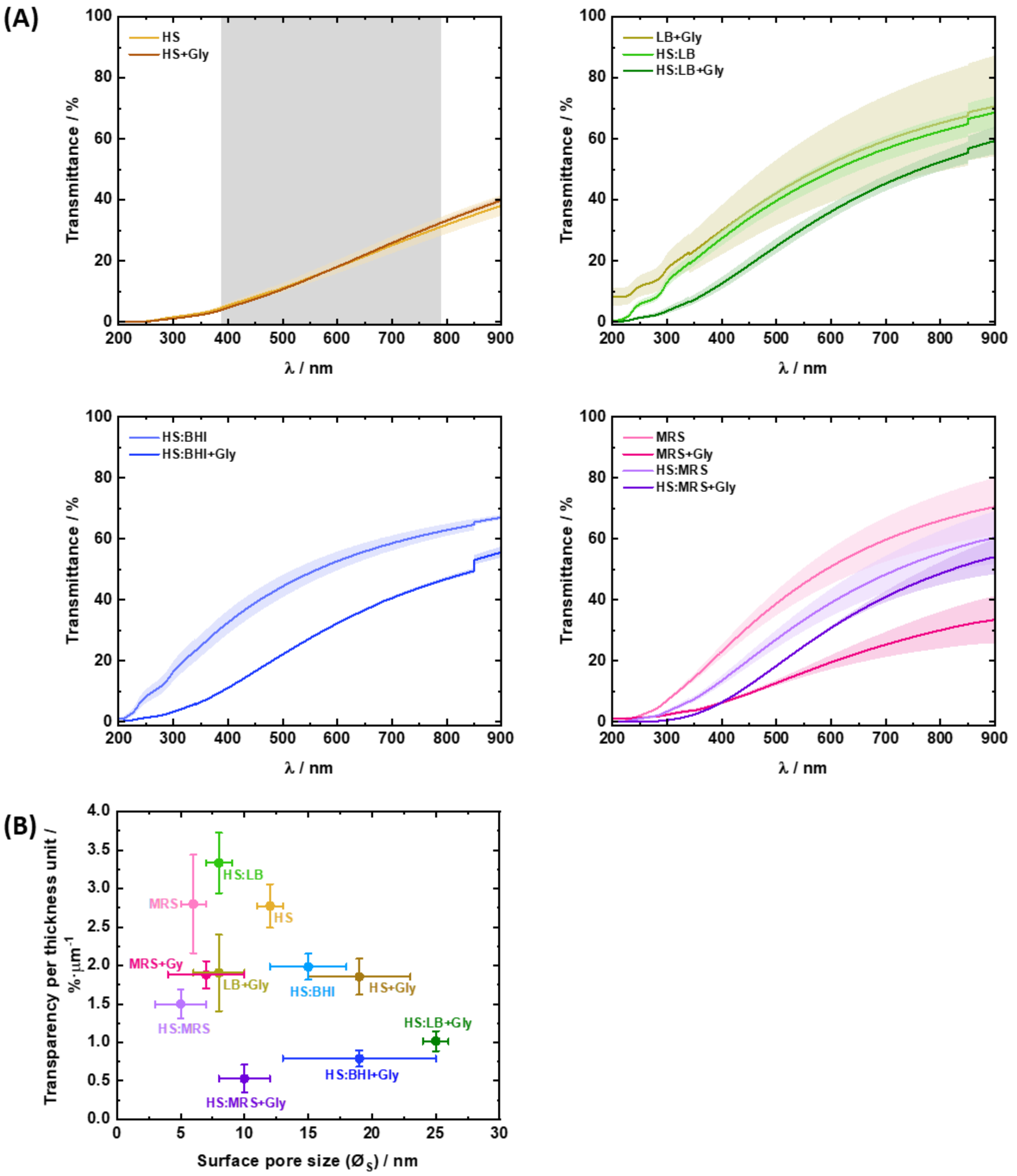

**Figure S9.** Water Holding Capacities (WHC) of BC pellicles produced in different media compositions. Depicted data (average ± standard deviation) are based in three biological replicates (N = 3, n = 9)

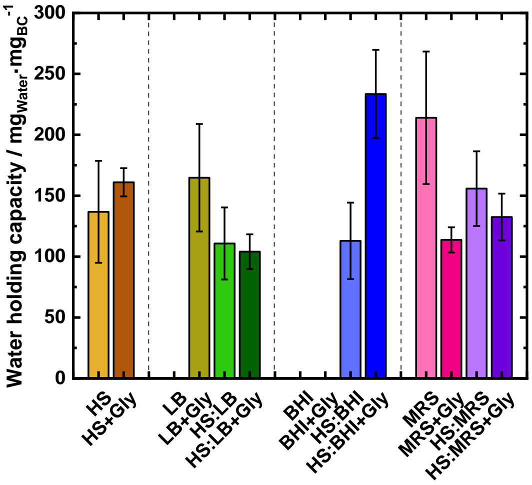

**Figure S 10**. Weight recovery of oven-dried (60 $^oC$, 18 h) BC samples obtained from different composition media in PBS buffer (0.1 M, pH 7.4) at 37 $^oC$ and 100 rpm orbital shaking. (N = 3, n = 1)

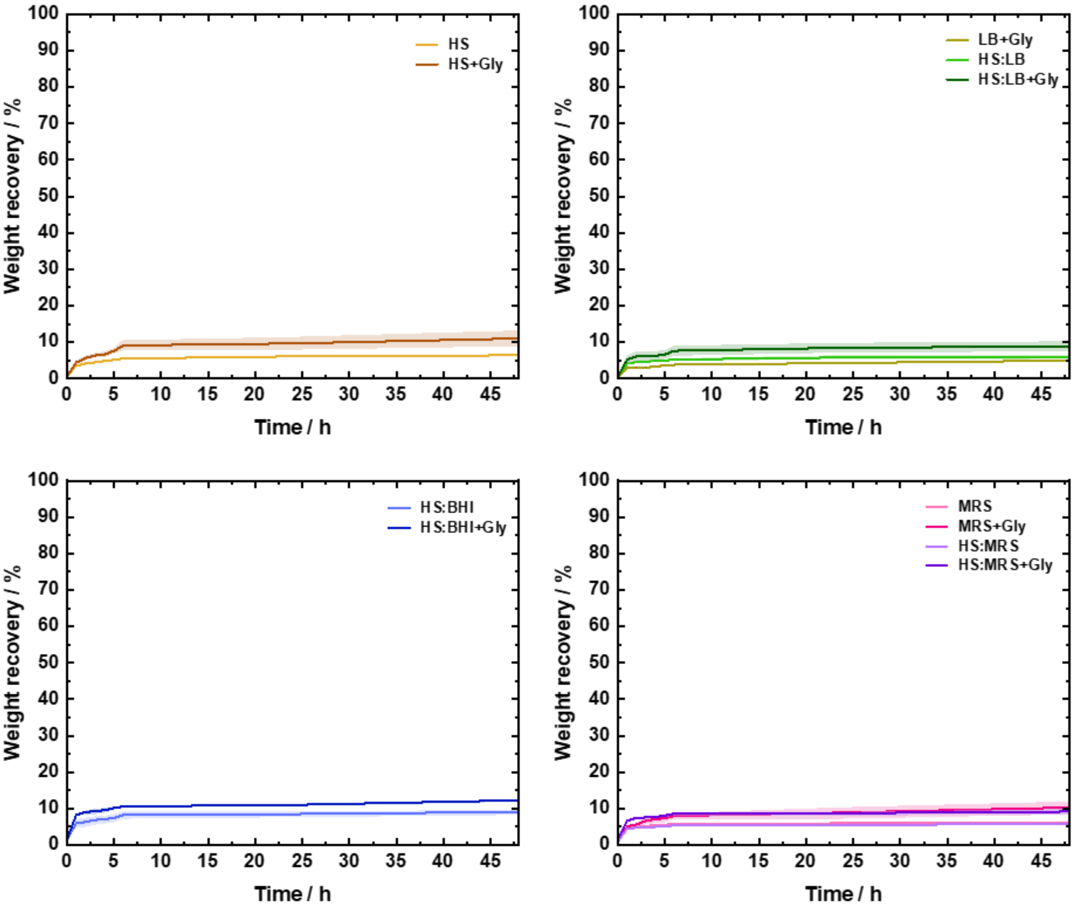

**Figure S 11.** Weight recovery of freeze-dried (4 $^oC$, 5 Pa, 48 h) BC samples obtained from different composition media in PBS buffer (0.1 M, pH 7.4) at 37 $^oC$ and 100RPM orbital shaking. (N = 3, n = 1)

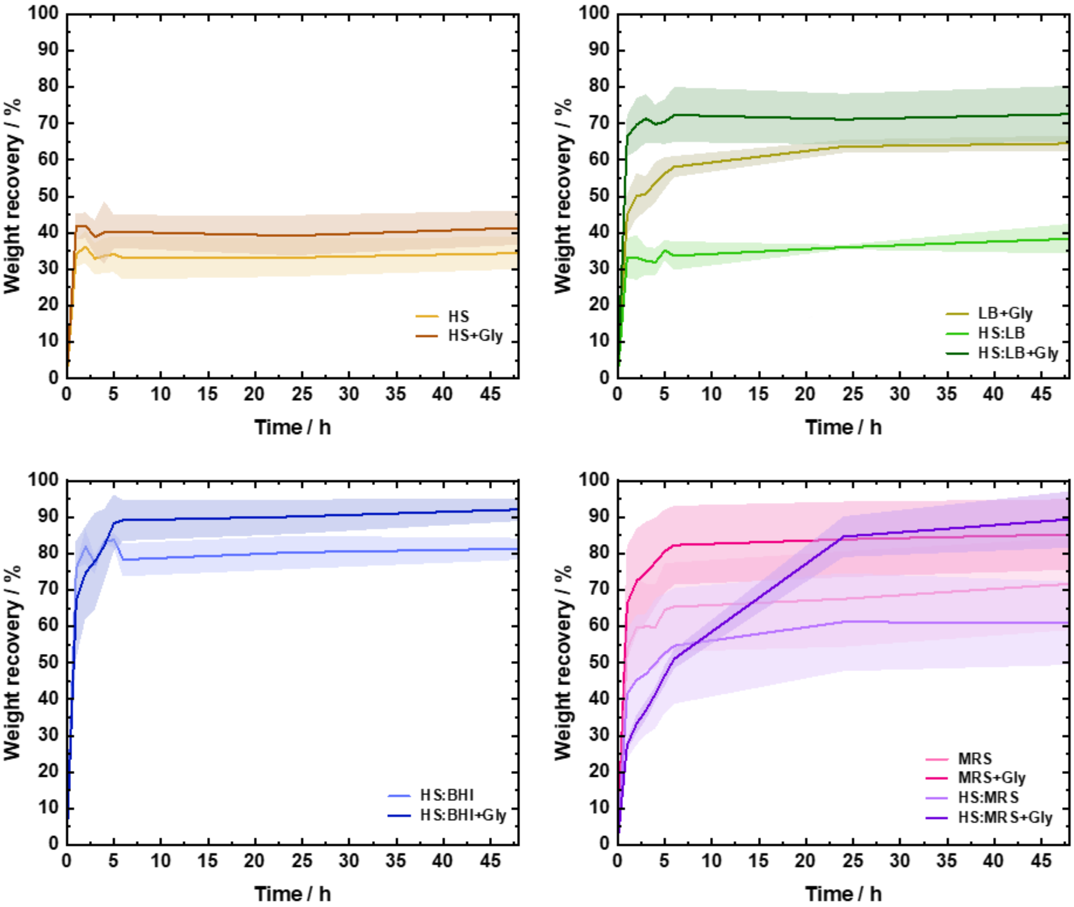


**Figure S 12**. Growth curve (LB medium, 37 $^oC$) of *E. coli* recovered from the cellulase digestion of BC@*E. coli* samples after 28 days storage at 4 $^oC$ or after freeze-drying and storage for 28 days at room temperature. Depicted data (average ± standard deviation) are based on three biological replicas (N = 3, n = 3).

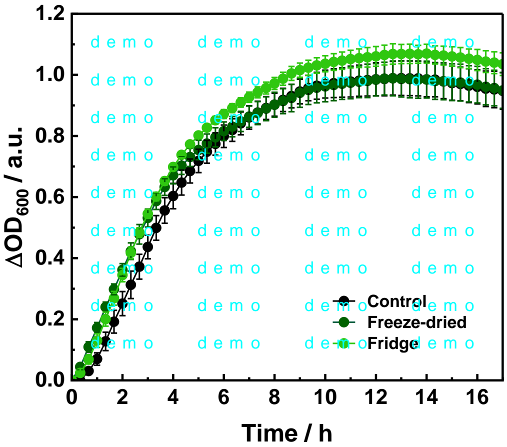

**Figure S 13**. Absolute climate change potential for the BC films fabrication.

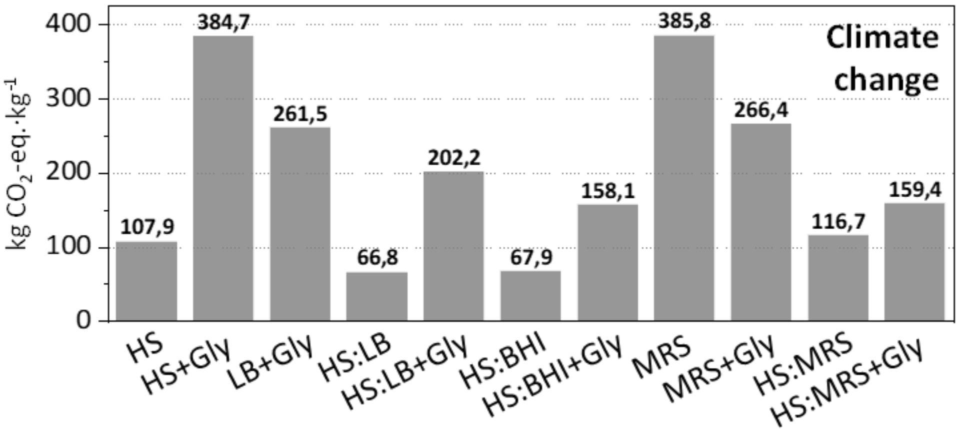

**Figure S 14**. Monte Carlo LCA analysis considering climate change for the eleven BC production strategies developed. The mean, standard deviation (SD), 5 % and 95 % confidence intervals are given.

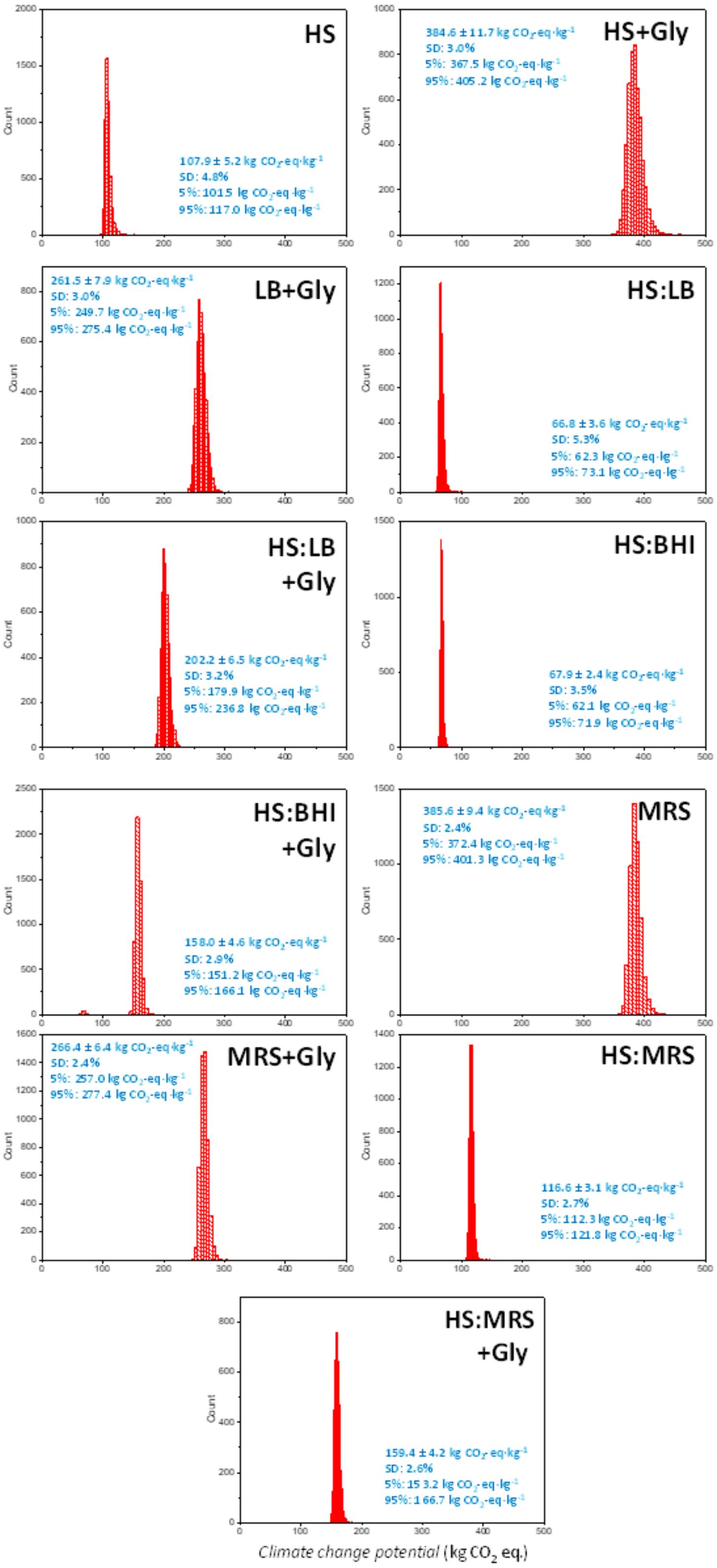

**Table S 6**. Material and energy inventory for "Agar" according to Yuan *et al*.[1]. * a proxy for marine biomass instead of algae

| Comment | Item | Amount (kg) | Source/provider |
|---|---|---|---|
| *Raw source* | *Marine biomass ** | 3.9649 | market for trout \| trout \| Cutoff, U - GLO |
| *Including washing, thawing, and extracting* | Water | 327.5654 | water production, deionised \| water, deionised \| Cutoff, U - Europe without Switzerland |
| *To freeze the algae* | Liquid nitrogen | 20.0000 | market for nitrogen, liquid \| nitrogen, liquid \| Cutoff, U - RER |
| *Electricity for processing* | Energy | 9.6826 kWh | market for electricity, medium voltage, renewable energy products \| electricity, medium voltage, renewable energy products \| Cutoff, U - CH |
| *Waste* | Waste water | 327.9448 | treatment of wastewater, average, wastewater treatment \| wastewater, average \| Cutoff, U - Europe without Switzerland |
| | Nitrogen gas | 20.0000 | Emission to air / unspecified |
| | *Gelidium amansii* Residues* | 2.5855 | treatment of average incineration residue, residual material landfill \| average incineration residue \| Cutoff, U - CH |
| **-** | **Agar** | **1.0000** | ***Process output*** |

**Table S 7**. Material and energy inventory for "BHI extract"

| Comment | Item | Amount (kg) | Source/provider |
|---|---|---|---|
| *Agar* | Agar | 0.020 | **Own process** |
| *Dextrose* | Glucose | 0.002 | glucose production \| glucose \| Cutoff, U - RER |
| *Protein* | Protein | 0.020 | protein pea production \| protein pea \| Cutoff, U - ES |
| *Meat* | Meat | 0.150 | market for red meat, live weight \| red meat, live weight \| Cutoff, U - GLO |
| *Salt* | NaCl | 0.005 | sodium chloride production, powder \| sodium chloride, powder \| Cutoff, U - RER |
| *Liquid medium* | Water | 0.803 | water production, deionised \| water, deionised \| Cutoff, U - Europe without Switzerland |
| **-** | **BHI extract** | **1.0000** | ***Process output*** |

**Table S 8**. Material and energy inventory for $K_2HPO4$.

$$2KOH + H_3PO_4 \rightarrow K_2HPO_4 + 2H_2O \qquad \text{Eq. S1}$$

| Comment | Item | Amount (kg) | Source/provider |
| --- | --- | --- | --- |
| - | $H_3PO_4$ | 0.5625 | purification of wet-process phosphoric acid to industrial grade, product in 85% solution state \| phosphoric acid, industrial grade, without water, in 85% solution state \| Cutoff, U - RER |
| - | KOH | 0.6448 | potassium hydroxide production \| potassium hydroxide \| Cutoff, U - RER |
| *Electricity for processing* | Energy | 2.500 MJ | market for electricity, medium voltage, renewable energy products \| electricity, medium voltage, renewable energy products \| Cutoff, U - CH |
| *Avoided product* | Water | 0.2066 | tap water production, conventional treatment \| tap water \| Cutoff, U - Europe without Switzerland |
| **-** | **$K_2HPO_4$** | **1.0000** | ***Process output*** |

**Table S 9**. Material and energy inventory for $KH_2PO_4$.

$$KOH + H_3PO_4 \rightarrow KH_2PO_4 + H_2O \qquad \text{Eq. S2}$$

| Comment | Item | Amount (kg) | Source/provider |
| --- | --- | --- | --- |
| - | $H_3PO_4$ | 0.7203 | purification of wet-process phosphoric acid to industrial grade, product in 85% solution state \| phosphoric acid, industrial grade, without water, in 85% solution state \| Cutoff, U - RER |
| - | KOH | 0.4125 | potassium hydroxide production \| potassium hydroxide \| Cutoff, U - RER |
| *Electricity for processing* | Energy | 3.000 MJ | market for electricity, medium voltage, renewable energy products \| electricity, medium voltage, renewable energy products \| Cutoff, U - CH |
| *Avoided product* | Water | 0.1323 | tap water production, conventional treatment \| tap water \| Cutoff, U - Europe without Switzerland |
| **-** | **$K_2HPO_4$** | **1.0000** | ***Process output*** |

**Table S 9**. Material and energy inventory for sodium acetate ($CH_3COONa$) from acetic acid ($CH_3COOH$).

$$CH_3COOH + NaOH \rightarrow CH_3COONa + H_2O \qquad \text{Eq. S3}$$

| Comment | Item | Amount (kg) | Source/provider |
| --- | --- | --- | --- |
| - | $CH_3CO_2H$ | 0.7322 | acetic acid production, from n-butane oxidation \| acetic acid \| Cutoff, U - RER |
| - | NaOH | 0.4876 | market for sodium hydroxide, without water, in 50% solution state \| sodium hydroxide, without water, in 50% solution state \| Cutoff, U - RER |
| *Electricity for processing* | Energy | 2.000 MJ | market for electricity, medium voltage, renewable energy products \| electricity, medium voltage, renewable energy products \| Cutoff, U - CH |
| *Avoided product* | Water | 0.2200 | tap water production, conventional treatment \| tap water \| Cutoff, U - Europe without Switzerland |
| **-** | **$CH_3CO_2Na$** | **1.0000** | ***Process output*** |

**Table S 10.** Materials and energy inventory for HS. On-site waste treatment needs are highlighted in grey.

| Item | Amount (kg) | Source/provider |
|---|---|---|
| Dextrose | 26.666 | glucose production \| glucose \| Cutoff, U - RER |
| Citrate | 1.600 | citric acid production \| citric acid \| Cutoff, S - RER |
| Glycerol | 0.000 | glycerine production, from epichlorohydrin \| glycerine \| Cutoff, U - RER |
| Sodium acetate | 0.000 | *Own process* |
| Peptone | 6.666 | fishmeal and fish oil production, 63-65% protein, from fresh anchovy and fish residues \| fishmeal, 63-65% protein \| Cutoff, U - RoW |
| Tryptone | 0.000 | |
| Yeast extract | 6.666 | market for fodder yeast \| fodder yeast \| Cutoff, U - GLO |
| NaCl | 0.000 | sodium chloride production, powder \| sodium chloride, powder \| Cutoff, U - RER |
| NaOH | 0.000 | market for sodium hydroxide, without water, in 50% solution state \| sodium hydroxide, without water, in 50% solution state \| Cutoff, U - RER |
| $K_2HPO_4$ | 0.000 | *Own process* |
| $KH_2PO_4$ | 2.613 | *Own process* |
| $MgSO_4$ | 0.000 | magnesium sulfate production \| magnesium sulfate \| Cutoff, U - RER |
| Sorbitan monooleate | 0.000 | non-ionic surfactant production, fatty acid derivate \| non-ionic surfactant \| Cutoff, U - GLO |
| BHI extract | 0.000 | *Own process* |
| Meat extract | 0.000 | market for red meat, live weight \| red meat, live weight \| Cutoff, U - GLO |
| Water | 1333.333 | water production, deionised \| water, deionised \| Cutoff, U - Europe without Switzerland |
| NaOH for purification (1%) | 0.00586 | market for sodium hydroxide, without water, in 50% solution state \| sodium hydroxide, without water, in 50% solution state \| Cutoff, U - RER |
| EtOH for purification (1%) | 21.94444 | ethanol, from fermentation, to market for ethanol, vehicle grade \| ethanol, without water, in 99.7% solution state, from fermentation, vehicle grade \| Cutoff, U - CH |
| Water for purification (1%) | 4947.36842 | water production, deionised \| water, deionised \| Cutoff, U - Europe without Switzerland |
| Electricity (1%) | 640 MJ | market for electricity, medium voltage, renewable energy products \| electricity, medium voltage, renewable energy products \| Cutoff, U - CH |
| Wastewater (1%) | 4969.31873 | treatment of wastewater from anaerobic digestion of whey, wastewater treatment, rural \| wastewater from anaerobic digestion of whey \| Cutoff, U - CH |
| **Bacterial cellulose** | **1.0000** | ***Process output*** |


1 L. Yuan, C. Liu, B. Li, S. Wang, H. Zhang, J. Sun and X. Mao, *Int. J. Biol. Macromol.*, 2024, **278**, 134663.
